# TMTpro-nDIA: Precursor Purity-Guided Reporter-Ion Quantification with Overlapping Narrow Windows for High-Throughput Multiplexed Proteomics

**DOI:** 10.64898/2026.12.02.770072

**Authors:** Xiaolian Ning, Jiaqin Chen, Chengkun Yu, Yuqi Zhu, Lin Huang, Xumin Zhang, Siqi Liu

## Abstract

Co-isolation interference remains a major obstacle when isobaric labeling is combined with data-independent acquisition (DIA), even with narrow isolation windows. We developed TMTpro-nDIA on the Orbitrap Astral, integrating overlapping narrow-window acquisition, direct peptide identification from DIA data (DIA-native identification), and precursor ion fraction (PIF)-guided reporter-ion quantification, with the TMTpro-nDIA Analyzer software. Because the PIF of a precursor varies across its MS/MS events, overlapping acquisition supplies complementary isolation contexts and increases the availability of high-purity spectra. In an *E. coli*/HeLa two-proteome mixture, TMTpro-nDIA identified approximately 3.3 and 2.2 times as many precursors and proteins, respectively, as data-dependent acquisition (DDA), with higher identification reproducibility, and overlapping acquisition yielded 3.6–14.0% more quantifiable precursors than non-overlapping acquisition after quality filtering. With combined PIF and intensity filtering, precursor and protein quantitative coverage increased by 21% and 24% relative to unfiltered DDA, and by 63% and 51% relative to comparably filtered DDA. Quantitative accuracy was comparable to that of DDA in channels without exogenous interference and showed less ratio compression with interference, although precision across technical replicates requires further improvement. Coordinating acquisition with spectrum selection thus converts DIA identification depth into greater quantitative coverage while partially mitigating co-isolation bias.

## INTRODUCTION

Proteomics provides molecular insight into the protein composition and dynamics, cellular physiological states, and the molecular mechanisms underlying human diseases^1,2^. Advances in single-cell proteomics, spatial proteomics, and large-scale clinical cohort studies have imposed increasingly stringent demands on proteomic technology^3–5^. Low-input analyses require high sensitivity to achieve sufficient proteome coverage, whereas large-scale studies demand high-throughput and robust analytical platforms. Reconciling deep proteome coverage with high analytical throughput therefore remains a central challenge in proteomics.

Isobaric labeling enables the analysis of multiple samples in a single run and also provides relative quantification and shared peptide identification across samples^6–8^. Among the available isobaric labeling reagents, tandem mass tags (TMT) have been widely adopted, and successive generations have progressively increased the multiplexing capacity^9,10^. TMT labeling was adopted early in single-cell proteomics, as exemplified by single-cell proteomics by mass spectrometry (SCoPE-MS)^11^, and has since become a key strategy in this field^12,13^. Given the limited peptide input available for single-cell analysis, SCoPE-MS relies on data-dependent acquisition (DDA), in which precursor selection is governed by precursor ion intensity. Stochastic precursor sampling and the limited dynamic range of precursor ion signals can therefore restrict the detection of low-abundance peptides^14,15^. By contrast, data-independent acquisition (DIA) systematically fragments all precursors within predefined isolation windows^16,17^, thereby providing broader and more consistent precursor sampling and enabling greater proteome coverage and identification reproducibility^18,19^. Combining isobaric labeling with DIA therefore offers a route to multiplexed quantification with deep proteome coverage. However, co-isolation and co-fragmentation of multiple precursors raise two analytical challenges. First, reporter ions derived from different co-isolated precursors are indistinguishable by mass within the same labeling channel, compromising quantitative accuracy^20^. Second, the multiplexed fragment ion information in DIA-derived MS2 spectra complicates peptide identification with the conventional database-search strategies developed for DDA data^21^.

In recent years, several studies have explored the integration of isobaric labeling with DIA. Wang et al. developed a DIA quantification strategy based on TMTpro complementary ions (TMTproC) and demonstrated advantages in peptide quantification, although its feasibility was assessed only in a TMTpro 3-plex configuration^22^. Guzman et al. introduced narrow-window DIA (nDIA) to increase precursor isolation purity and reduce co-fragmentation interference by narrowing the isolation windows, providing a route toward more accurate DIA quantification^23^. Such narrow-window acquisition requires high MS acquisition rates, and the Orbitrap Astral ^24^ provides the instrumental capabilities required to combine nDIA with isobaric labeling. Kang et al. achieved deep identification of TMTpro-labeled peptides by using 0.6 Th isolation windows on the Orbitrap Astral in conjunction with the mPE-MMR algorithm. Their study, however, focused primarily on identification performance and provided only a limited systematic evaluation of quantitative accuracy; moreover, conversion of the DIA data into pseudo-DDA spectra for database searching restricted the direct use of the information contained in the original DIA data^25^. During our manuscript preparation, Thierer et al. reported a systematic evaluation of a DIA-TMTpro 18-plex workflow on the Orbitrap Astral in a preprint^26^. Co-isolation interference was shown to cause reporter-ion ratio compression or inflation, and the identification depth advantage of DIA was largely lost after quality filtering. Whether complementary precursor isolation contexts can be combined with precursor-specific spectrum selection to mitigate co-isolation interference while preserving quantitative coverage has, however, remained insufficiently explored.

Here, we developed TMTpro-nDIA on the Orbitrap Astral by integrating three methodological components: (i) overlapping narrow-window acquisition, which provides complementary isolation contexts for individual precursors and increases the availability of MS2 spectra with high precursor isolation purity; (ii) DIA-native identification, which employs the peptide-centric approach implemented in DIA-NN to identify TMTpro-labeled peptides directly from DIA data on the basis of precursor ion information, retention time (RT), and a predicted spectral library, without conversion to pseudo-DDA spectra; and (iii) precursor ion fraction (PIF)-guided reporter-ion quantification, in which precursor isolation purity is evaluated across candidate MS2 spectra and reporter-ion signals are extracted from the spectrum with the highest PIF to mitigate co-isolation interference. To support reporter-ion quantification, we developed TMTpro-nDIA Analyzer, a Python-based software tool that matches DIA identification results to raw MS2 spectra, calculates PIF, selects quantitative spectra, extracts reporter-ion intensities, and corrects for isotopic impurities. Together, these components provide an integrated workflow for DIA acquisition, deep identification, and multiplexed quantification of TMTpro-labeled samples.

## EXPERIMENTAL SECTION

### Cell Culture and Harvest

HeLa cells (ATCC) were maintained as monolayers in Dulbecco’s modified Eagle’s medium (DMEM) supplemented with 10% fetal bovine serum at 37 °C in a humidified atmosphere containing 5% CO2. *E. coli* strain DH5α was grown overnight at 37 °C in Luria-Bertani medium (10 g/L NaCl, 10 g/L tryptone, and 5 g/L yeast extract). Cells were harvested by centrifugation at 1,000 g and 4 °C for 5 min and washed three times with phosphate-buffered saline (PBS).

### Protein Extraction, Reduction, and Alkylation

The harvested cells were resuspended in lysis buffer containing 4% (w/v) SDS and 100 mM triethylammonium bicarbonate (TEAB). The slurry solution was sonicated for 15 min (5 s pulses with 5 s intervals) in an ice bath, and the supernatant was collected by centrifugation at 20,000 g and 4 °C for 20 min. A 20 μL aliquot was kept for protein determination using a bicinchoninic acid (BCA) assay. Proteins were then reduced with 10 mM dithiothreitol (DTT) at 37 °C for 30 min and alkylated with 25 mM iodoacetamide at room temperature for 45 min in the dark. The protein solution was diluted to 1 mg/mL with lysis buffer before digestion.

### Protein Digestion and TMTpro Labeling Reaction

Digestion was performed using single-pot, solid-phase-enhanced sample preparation (SP3)^27^. Proteins were mixed with SP3 beads at a bead-to-protein ratio of 10:1, and acetonitrile (ACN) was added to a final concentration of 70%. After brief sonication and two 10 min incubations, the sample was placed on a magnetic rack and the supernatant was removed. The beads were washed with 100% ACN twice. Finally, the beads were resuspended in 5 mM TEAB, and trypsin was added at an enzyme-to-protein ratio of 1:50, followed by digestion at 37 °C for 12 h. The solution was then centrifuged to remove debris. Peptides were labeled with TMTpro reagents (Thermo Fisher Scientific, Waltham, MA, USA). TMTpro reagents dissolved in anhydrous ACN were added to the peptide solutions in 200 mM HEPES (pH 8.5) at a peptide-to-reagent ratio of 1:2 (w/w), and the mixtures were incubated at 25 °C for 1 h. Excess TMTpro reagent was quenched with 0.5% hydroxylamine at 25 °C for 15 min. The solutions were then vacuum-dried to remove ACN. The TMTpro-labeled peptide samples were pooled according to a predefined mixing scheme. Equal amounts of the TMTpro-labeled HeLa peptides (relative amount = 8) were pooled into channels 127N, 127C, 128N, 130N, 131N, and 132N. The TMTpro-labeled *E. coli* peptides were mixed at relative amounts of 2, 4, and 8 across channels 127N–129C and 130N–135N to generate predefined quantitative ratios. Although a TMTpro 18-plex reagent set was used, peptide samples were assigned to only 12 of the 18 channels, leaving the remaining six channels without labeled peptide samples.

### Liquid Chromatography–Mass Spectrometry Analysis

#### Liquid Chromatography

TMTpro-labeled peptides were resuspended in 0.1% formic acid (FA) and separated using a Vanquish Neo nano-UHPLC system (Thermo Fisher Scientific). Peptides were loaded directly onto an in-house-packed C18 reversed-phase analytical column (75 μm i.d. × 25 cm, 1.9 μm particle size; ReproSil-Pur 120 C18-AQ, Dr. Maisch GmbH, Germany). Mobile phase A consisted of water containing 0.1% FA, and mobile phase B consisted of 80% acetonitrile containing 0.1% FA. Three liquid chromatography (LC) gradients (60, 45, and 30 min) were evaluated as follows:

#### 60 min gradient

0–5 min, 9–12% B at 0.5 μL/min; 5–6 min, 12–13% B with flow reduced to 0.25 μL/min; 6–50 min, 13–35% B at 0.25 μL/min; 50–54 min, 35–44% B; 54–56 min, 44–60% B; 56–58 min, 60–100% B with flow increased to 0.5 μL/min; and 58–60 min, 100% B for column washing.

#### 45 min gradient

0–4 min, 9–12% B at 0.5 μL/min; 4–4.5 min, 12–13% B with flow reduced to 0.25 μL/min; 4.5–36.5 min, 13–35% B at 0.25 μL/min; 36.5–39 min, 35– 44% B; 39–41 min, 44–60% B; 41–43 min, 60–100% B with flow increased to 0.5 μL/min; and 43–45 min, 100% B for column washing.

#### 30 min gradient

0–3 min, 9–12% B at 0.5 μL/min; 3–3.5 min, 12–13% B with flow reduced to 0.25 μL/min; 3.5–23 min, 13–35% B at 0.25 μL/min; 23–25 min, 35–44% B; 25–26 min, 44–60% B; 26–28 min, 60–100% B with flow increased to 0.5 μL/min; and 28–30 min, 100% B for column washing.

Eluted peptides were subjected to gas-phase separation using a field asymmetric waveform ion mobility spectrometry (FAIMS) interface operated at a compensation voltage of −45 V and were then analyzed on an Orbitrap Astral mass spectrometer (Thermo Fisher Scientific).

#### DIA Data Acquisition

For DIA acquisition, overlapping and non-overlapping nDIA were performed using isolation window widths of 0.8, 1.0, and 2.0 Th. The detailed isolation window ranges and offsets are provided in Table S1. MS1 scans were acquired using the Orbitrap mass analyzer at a resolution of 240,000 over an m/z range of 440– 950, with a normalized automatic gain control (AGC) target of 500% and a maximum injection time of 10 ms. MS2 scans were acquired using the Astral mass analyzer following higher-energy collisional dissociation (HCD) at a normalized collision energy (NCE) of 35%. MS2 spectra were acquired over an m/z range of 110–2000, with a normalized AGC target of 500% and a maximum injection time of 6 ms.

#### DDA Data Acquisition

DDA experiments were performed on the same mass spectrometer using the same LC and FAIMS conditions, with the following MS acquisition parameters. MS1 scans were acquired using the Orbitrap mass analyzer at a resolution of 180,000 over an m/z range of 400–1200, with a normalized AGC target of 300% and a maximum injection time of 50 ms. Data-dependent MS2 scans were acquired using a cycle time of 3 s and an isolation window width of 0.7 Th. Precursors were fragmented by HCD at an NCE of 35%, and fragment ions were analyzed using the Astral mass analyzer over an m/z range of 110–2000, with a normalized AGC target of 200% and a maximum injection time of 20 ms.

### DIA and DDA Data Processing

#### Predicted Spectral Library Generation

An in silico spectral library of TMTpro-labeled peptides was generated from FASTA protein sequences using DIA-NN (version 2.3.1 Academia). TMTpro labeling (+304.207145 Da) at peptide N-termini and lysine residues and carbamidomethylation (+57.021464 Da) of cysteine residues were specified as fixed modifications using the command-line options --fixed-mod TMTpro, 304.207145, nK and --fixed-mod Carbamidomethyl, 57.021464, C, respectively. Retention times and fragment ion intensities were predicted using the built-in prediction models in DIA-NN. The library covered a precursor m/z range of 400–1600, precursor charge states of 1–4, and a fragment ion m/z range of 200–2000, with up to 12 predicted b- and y-type fragment ions per precursor.

#### DIA Data Processing

Raw DIA data were searched against the predicted spectral library using DIA-NN in single-pass mode with match between runs (MBR) disabled. Both MS1 and MS2 mass tolerances were set to 10 ppm. Identifications were filtered at a 1% false discovery rate (FDR) at both the precursor and the protein group level.

#### DDA Data Processing

Raw DDA data were searched using the Sequest HT^28^ node in Proteome Discoverer (version 2.5, Thermo Fisher Scientific) against the same combined FASTA database. Up to two missed cleavages were allowed. Carbamidomethylation of cysteine residues and TMTpro labeling (+304.207145 Da) at peptide N-termini and lysine residues were specified as fixed modifications.

Methionine oxidation was specified as a variable modification, with a maximum of two variable modifications per peptide. TMTpro 18-plex was selected for reporter-ion quantification. Peptide-spectrum matches (PSMs) were validated with Percolator^29^ at a 1% FDR, and protein identifications were filtered at a 1% protein-level FDR.

### PIF-Guided Reporter-Ion Quantification

To enable precursor-level quantification of TMTpro-nDIA data, we developed TMTpro-nDIA Analyzer, a Python-based software package that integrates DIA identification results with raw mass spectra for candidate MS2 spectrum matching, PIF calculation, spectrum selection, reporter-ion extraction, and isotopic impurity correction.

#### Raw Data Conversion and Candidate MS2 Spectrum Matching

Thermo RAW files were converted to mzML format using ProteoWizard MSConvert^30^ (version 3.0.25339) with zlib compression and vendor peak picking for both MS1 and MS2 spectra. Precursor identification information was retrieved from the report.parquet file generated by DIA-NN and matched to candidate MS2 spectra in the corresponding mzML files. Candidate MS2 acquisition events were identified according to two criteria: (1) the MS2 acquisition time fell within the chromatographic elution range defined by RT.Start and RT.Stop reported by DIA-NN, including both boundaries; and (2) the m/z of either the monoisotopic peak (M+0) or the first isotope peak (M+1) of the target precursor fell within the corresponding isolation window. No additional fixed RT window was imposed. Because a precursor could be associated with multiple MS2 spectra and an MS2 spectrum could match multiple precursors, each precursor–spectrum pair was recorded separately for subsequent PIF calculation.

#### Precursor Ion Fraction Calculation

PIF was calculated independently for each precursor–spectrum pair to estimate precursor isolation purity at the corresponding MS2 acquisition time. The theoretical m/z values of the first five isotope peaks (M+0 to M+4) of the target precursor within the MS2 isolation window were matched to experimental MS1 centroid peaks using a mass tolerance of ±10 ppm. For the two MS1 scans immediately preceding and following the MS2 scan, the summed intensity of the matched target isotope peaks and the total intensity of all centroid peaks within the isolation window were calculated separately. Both intensities were then interpolated to the corresponding MS2 acquisition time. PIF was calculated as follows:

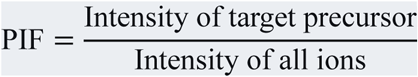

Here, the intensity of the target precursor refers to the summed intensity of its matched isotope peaks within the isolation window, whereas the intensity of all ions refers to the summed intensity of all MS1 centroid peaks within the same isolation window. A candidate MS2 acquisition event was considered valid for PIF calculation only if the corresponding scan was present in the mzML file, had a valid isolation window, and was flanked by two MS1 scans with RTs spanning the MS2 acquisition time. Both interpolated intensities were required to be greater than zero. Only candidate MS2 spectra with successfully calculated PIF values were retained for subsequent spectrum selection.

#### PIF-Guided MS2 Spectrum Selection

Candidate MS2 spectra were ranked for each precursor by decreasing PIF, target isotope-envelope intensity, and number of matched isotope peaks, followed by increasing RT distance from the chromatographic peak apex. When multiple precursors competed for the same MS2 spectrum, priority was determined using these criteria. Precursors that lost a competing spectrum were reassigned to their next available candidate spectra until no further assignments could be made. Each MS2 spectrum was assigned to at most one precursor, and each precursor retained at most one MS2 spectrum for reporter-ion quantification. No minimum PIF threshold was imposed during spectrum selection.

#### Reporter-Ion Extraction and Isotopic Impurity Correction

Following spectrum selection, all 18 TMTpro reporter ions were extracted from the selected MS2 spectrum based on their theoretical m/z values using a mass tolerance of ±5 ppm. When multiple centroid peaks were matched within the extraction window of a reporter ion, their intensities were summed. Reporter ions without matched peaks were assigned an intensity of zero. Although only 12 channels contained labeled peptide samples, isotopic impurities could contribute reporter-ion signals to the six unused channels. Therefore, all 18 reporter-ion intensities were included in isotopic impurity correction. An 18 × 18 correction matrix was constructed by normalizing the manufacturer-provided relative isotopic abundances for each TMTpro reagent and mapping the resulting fractions to the corresponding reporter-ion channels. Corrected intensities were obtained by multiplying the observed reporter-ion intensity vector by the inverse of the correction matrix, with negative values set to zero. Only the corrected reporter-ion intensities from the 12 experimental channels were used for subsequent precursor-level quantitative analysis.

### Quantitative Quality Control

A two-step quality filtering strategy was applied to the precursor-level quantification results to mitigate quantitative errors associated with co-isolation interference and low reporter-ion intensities.

#### PIF Filtering

Precursors whose selected quantitative MS2 spectra had PIF ≥70% were retained. Different PIF thresholds were evaluated to assess the trade-off between quantitative accuracy and coverage.

#### Reporter-Ion Intensity Filtering

For each precursor retained after PIF filtering, the minimum isotopically corrected reporter-ion intensity across the 12 experimental channels was used as the intensity metric. Precursors were ranked in ascending order according to this metric, and the lowest-intensity 10% of the PIF-filtered precursors were removed. The effect of intensity filtering was evaluated by varying the proportion of removed precursors from 0% to 50%.

#### Quality Filtering of DDA Data

For comparison under comparable quality filtering conditions, DDA precursors with an isolation interference of ≤30% were retained. The same reporter-ion intensity filtering procedure was subsequently applied, removing the lowest-intensity 10% of the remaining precursors based on the minimum isotopically corrected reporter-ion intensity across the 12 experimental channels. DDA quantification results without these additional quality filters were retained as an unfiltered reference.

## RESULTS AND DISCUSSION

### Design and Core Analytical Strategies of TMTpro-nDIA

Combining DIA with isobaric labeling for quantitative proteomics requires addressing three analytical challenges: mitigating precursor co-isolation interference, identifying labeled peptides directly from DIA data, and ensuring that reporter-ion signals are accurately assigned to the identified precursors. To meet these challenges, we developed TMTpro-nDIA, which comprises three modules: precursor acquisition, peptide identification, and reporter-ion quantification (Figure 1).

**Figure 1.**
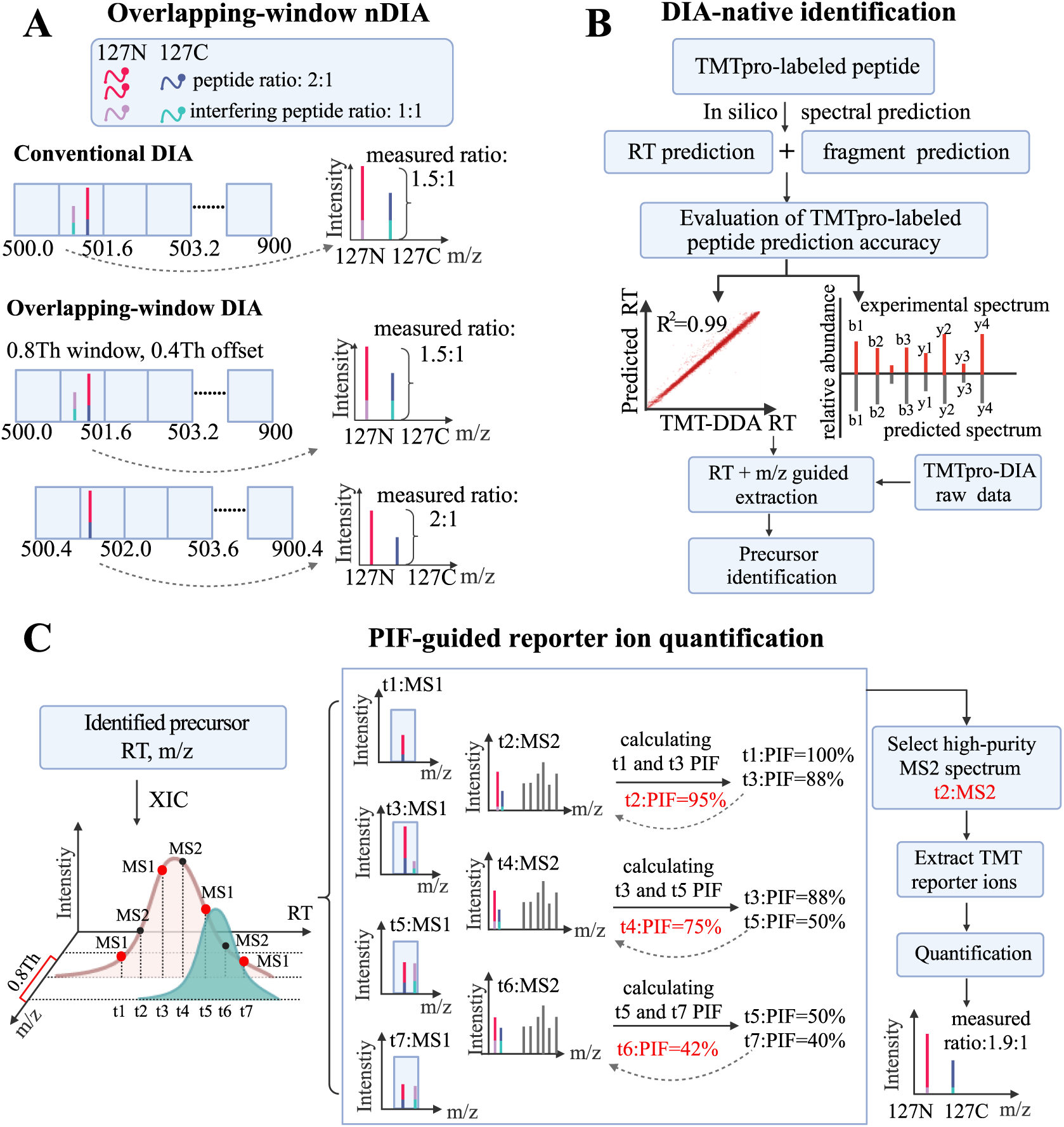
Schematic overview of the TMTpro-nDIA workflow. (A) Overlapping narrow-window acquisition. Compared with conventional non-overlapping nDIA, two staggered series of 0.8 Th isolation windows offset by 0.4 Th provide complementary isolation contexts for the same precursor, generating multiple candidate MS2 spectra with distinct precursor isolation purities and reporter-ion contributions. (B) DIA-native identification of TMTpro-labeled peptides. Predicted RTs and fragment ion intensities are evaluated against experimental DDA data. RT- and m/z-guided extraction of fragment ion signals from raw DIA data enables precursor identification and elution peak localization. (C) PIF-guided reporter-ion quantification. Candidate MS2 spectra are matched to the identified precursor based on its RT and m/z. PIF values for individual MS2 acquisition events are determined using the adjacent MS1 scans, and the MS2 spectrum with the highest PIF is selected for TMTpro reporter-ion extraction and subsequent quantification. The chromatographic profiles, spectra, reporter-ion ratios, PIF values, and R² shown in this figure are illustrative and do not represent experimental measurements.

Although nDIA improves precursor selectivity by narrowing the isolation window^23^, co-isolation interference remains a major obstacle to the quantification of TMTpro-labeled peptides. Because the TMTpro-labeled forms of a given peptide from different samples share the same precursor m/z, the corresponding MS1 signals represent the combined contributions of the different samples. Ideally, the corresponding MS2 reporter-ion intensities would reflect the relative peptide abundances across samples; in practice, reporter-ion signals from co-isolated precursors contribute to the measured intensities and cause deviations from the true abundance ratios. Narrowing the isolation windows alone is therefore insufficient to eliminate co-isolation interference, which highlights the need to exploit MS2 information acquired under different isolation contexts. In conventional DIA, Amodei et al. introduced overlapping-window acquisition coupled with spectral demultiplexing to improve precursor resolution while maintaining acquisition speed and m/z coverage^31^. Searle et al. subsequently applied this strategy to chromatogram library generation, improving peptide identification and quantification^32^. Inspired by these studies, we incorporated staggered isolation windows into nDIA to establish an overlapping narrow-window acquisition strategy (Figure 1A). Specifically, two staggered series of 0.8 Th isolation windows offset by 0.4 Th were configured to cover the same target m/z range. Within each acquisition cycle, MS2 scans were acquired sequentially with the first window series, with an MS1 scan inserted after every 100 MS2 scans. The second window series, offset by 0.4 Th, was subsequently acquired at the same MS1 sampling frequency (Table S1). The two window series were acquired sequentially and repeatedly, providing complementary isolation contexts for individual precursors at different acquisition times and generating multiple candidate MS2 spectra. This acquisition strategy serves two purposes. First, the multiple MS2 spectra provide complementary fragment ion information for DIA-native identification. Second, the distinct co-isolation backgrounds among the candidate spectra allow precursor isolation purity assessment and quantitative spectrum selection, thereby enabling precursor-specific TMTpro reporter-ion quantification.

For peptide identification, we employed a predicted spectral library-based DIA-native identification strategy to identify TMTpro-labeled peptides directly from DIA data without conversion to pseudo-DDA spectra (Figure 1B). Because chemical modifications can alter peptide ionization, fragmentation, and RT, accurate prediction of RT and fragment ion intensities is important for the direct DIA identification of modified peptides. Gabriel et al. developed Prosit-TMT, a deep learning model trained on a large-scale synthetic peptide library, to predict RT and fragment ion intensities of TMT-labeled peptides^33^. Building on this concept, we used the prediction models implemented in DIA-NN to generate RTs and fragment ion information for TMTpro-labeled peptides and evaluated the agreement between the predictions and the experimental observations using an independent DDA dataset. This predicted information was then used to score candidate peptides directly from DIA data by integrating precursor mass matching, RT, and fragment ion co-elution, enabling DIA-native identification of TMTpro-labeled peptides. Unlike pseudo-DDA conversion strategies, DIA-native identification directly utilizes precursor and fragment ion chromatographic profiles for peptide identification and elution peak localization. The resulting precursor identifications and RTs allow multiple candidate MS2 spectra to be retrieved from the raw data, providing the basis for the subsequent PIF-guided spectrum selection and reporter-ion quantification.

Despite the increased precursor selectivity afforded by narrow isolation windows, individual MS2 spectra may still contain fragment and reporter ions from multiple co-isolated precursors. Optimization of the acquisition parameters alone is therefore insufficient to eliminate co-isolation interference, and additional spectrum selection is required during data analysis. The PIF metric introduced by Michalski et al. quantifies the relative signal contribution of a target precursor within a given isolation window^34^ and can therefore be used to compare precursor isolation purity among candidate MS2 acquisition events. Accordingly, we established a PIF-guided reporter-ion quantification strategy that performs precursor-specific spectrum selection on the multiple candidate MS2 spectra generated by overlapping acquisition (Figure 1C). For each precursor identified through DIA-native identification, candidate MS2 spectra were first retrieved within its chromatographic elution range. The MS1 scans immediately preceding and following each MS2 acquisition event were then used to determine the isotopic envelope of the target precursor and calculate its PIF within the corresponding isolation window. Because a given precursor experiences distinct co-isolation backgrounds in offset windows, its candidate MS2 spectra exhibit heterogeneous PIF values. The MS2 spectrum with the highest PIF was selected for TMTpro reporter-ion extraction and subsequent quantification, which prioritizes spectra with a larger relative contribution from the target precursor and thereby mitigates co-isolation interference in reporter-ion quantification.

### Validation and Performance Evaluation of DIA-Native Identification

To systematically evaluate the analytical performance of TMTpro-nDIA, we constructed a TMTpro-labeled two-proteome mixture comprising *E. coli* and HeLa proteomes (Figure 2A). Twelve of the 18 TMTpro channels were used, with *E. coli* peptides mixed at nominal abundance ratios of 2:4:8, repeated across four sets of three channels. Equal amounts of HeLa peptides were added to six channels (127N, 127C, 128N, 130N, 131N, and 132N) to simulate co-isolation interference from exogenous peptides. The channels were therefore classified as containing exogenous interference (*E. coli* + HeLa) or not (*E. coli* only). The 12 channels were further divided into two groups based on reporter-ion mass spacing. The 127N–129C group comprised three N/C channel pairs with an intrapair mass spacing of approximately 6.3 mDa, whereas the 130N–135N group comprised six channels whose reporter ions were spaced approximately 1.0 Da apart. Both groups contained equal numbers of channels with and without exogenous interference (three each) and shared the same sample composition and nominal abundance ratios. This balanced design allowed the effects of exogenous interference and reporter-ion mass spacing to be evaluated separately.

**Figure 2.**
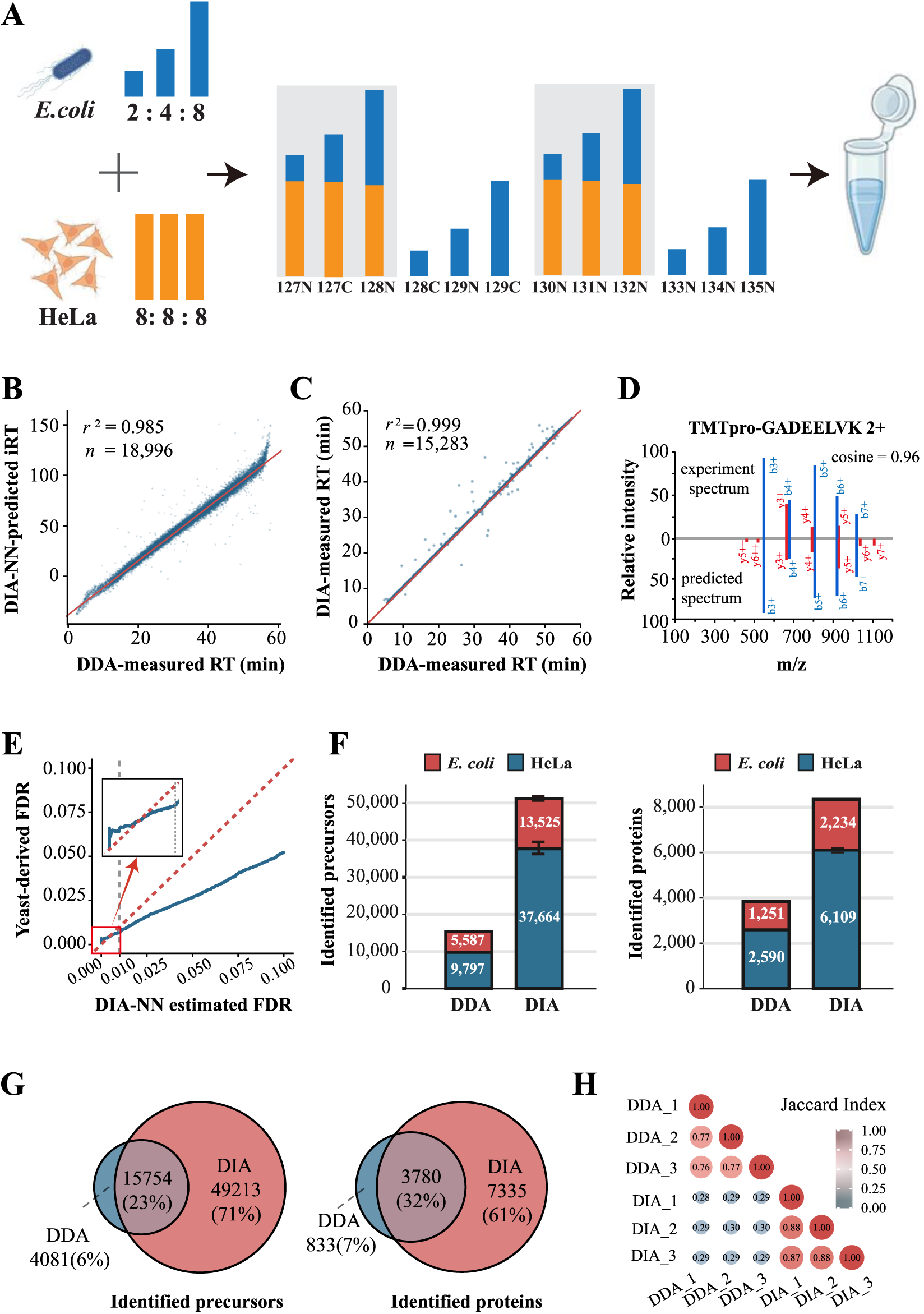
Validation and performance evaluation of DIA-native identification in TMTpro-nDIA. (A) Experimental design of the TMTpro-labeled *E. coli*/HeLa two-proteome mixture. *E. coli* peptides were mixed at nominal abundance ratios of 2:4:8, and equal amounts of HeLa peptides were added to six of the 12 channels to simulate exogenous interference. (B) Correlation between DIA-NN-predicted iRTs without experimental RT calibration and DDA-measured RTs. (C) Correlation between the measured RTs of precursors identified by both DIA and DDA. The squared Pearson correlation coefficient (r²) and the number of matched precursors (n) are shown in panels B and C. (D) Mirror plot comparing the experimental and DIA-NN-predicted MS2 spectra of the doubly charged peptide TMTpro-GADEELVK²⁺, with the cosine similarity indicated. (E) Comparison of the precursor-level yeast-derived FDR and DIA-NN-estimated FDR. The red dashed line represents the y = x reference line, and the inset shows an enlarged view of the low-FDR region. The gray dashed line indicates the 1% FDR threshold. (F) Numbers of precursors and proteins identified by DDA and TMTpro-nDIA (DIA), with species-specific identification counts shown in different colors. Data are presented as means of three technical replicates. (G) Overlap of precursor and protein identifications between DDA and TMTpro-nDIA, based on the unions of identification sets across three technical replicates. The numbers and percentages indicate the shared and method-specific identifications. (H) Pairwise Jaccard indices of protein identification sets within and between the two acquisition methods across three technical replicates.

The RT and fragment ion prediction models in DIA-NN have previously been evaluated using conventional proteomics data^35^. However, TMTpro labeling can alter the chromatographic retention and fragmentation behavior of peptides^33^, so previous evaluations of prediction performance may not be directly applicable to the TMTpro-labeled system. We therefore assessed the agreement between DIA-NN predictions and experimental observations for TMTpro-labeled peptides to determine whether these predictions are suitable for DIA-native identification. We first compared the indexed retention times (iRTs) predicted by DIA-NN from FASTA sequences, without experimental RT calibration, with the RTs measured by DDA. The predicted iRTs and measured RTs showed a strong linear correlation (Pearson’s r² = 0.985; Figure 2B), indicating that the RT prediction model in DIA-NN can describe the relative chromatographic retention behavior of TMTpro-labeled peptides. To further evaluate chromatographic peak localization by DIA-NN in experimental DIA data, we compared the measured RTs of the precursors identified by both DIA and DDA. The measured RTs also showed a strong linear correlation (Pearson’s r² = 0.999; Figure 2C), supporting the use of DIA-NN for chromatographic peak localization in the TMTpro-labeled system.

In addition to RT, we evaluated fragment ion prediction by calculating the cosine similarity between experimental MS2 spectra and DIA-NN-predicted spectra for each identified precursor across three technical replicates, using only the b- and y-type fragment ions included in the predicted spectral library. The cosine similarity distributions largely overlapped across the three replicates, with median values ranging from 0.824 to 0.827 (Figure S1), indicating good overall agreement between the predicted and experimental spectra. For example, the experimental and predicted MS2 spectra of the doubly charged peptide TMTpro-GADEELVK²⁺ showed good agreement in fragment ion composition and relative intensities, with a cosine similarity of 0.96 (Figure 2D).

Together, these results indicate that the RT and fragment ion predictions by DIA-NN capture the chromatographic retention and fragmentation behavior of TMTpro-labeled peptides in our experimental system. The strong correlation between the RTs determined by DIA-NN and those measured by DDA further supports chromatographic peak localization and provides a basis for DIA-native identification and for retrieving candidate MS2 spectra.

Although the DIA-NN predictions agreed well with the experimental observations for TMTpro-labeled peptides, this agreement does not by itself establish the statistical reliability of the identifications. FDR control by DIA-NN, which is based on the target–decoy strategy, has been evaluated with conventional DIA data, but an independent assessment in the TMTpro-labeled system is still needed. To this end, we added a yeast proteome that was not expected to be present in the samples to the search space as an external entrapment database. The yeast-derived precursor identifications were then used to estimate the precursor-level FDR (hereafter, yeast-derived FDR), which was compared with the DIA-NN-estimated FDR (Figure 2E). Across the range examined, the yeast-derived FDR increased with the DIA-NN-estimated FDR, but the two estimates deviated from each other in different FDR ranges. When the DIA-NN-estimated FDR was below 0.005, the yeast-derived FDR was slightly above the y = x reference line, suggesting a slight underestimation of the error rate in this range. In contrast, in the 0.005–0.1 range, the yeast-derived FDR was generally below the reference line, suggesting that the FDR estimates were conservative in this range. Notably, near the commonly used 1% FDR threshold, the yeast-derived FDR did not exceed the corresponding DIA-NN-estimated FDR, providing empirical support for precursor-level FDR control by DIA-NN in the present experimental system.

To evaluate the identification performance of TMTpro-nDIA, we compared its identification coverage and reproducibility with those of DDA. On the basis of the mean identification counts across three technical replicates, TMTpro-nDIA identified approximately 3.3 and 2.2 times as many precursors (51,189 vs 15,384) and proteins (8,343 vs 3,841), respectively, as DDA (Figure 2F). To determine whether the increased identification coverage came at the cost of DDA identifications, we compared the unions of the identification sets across the three technical replicates for each method; the results for individual replicates are shown in Figure S2. TMTpro-nDIA recovered approximately 80% of the precursors and 82% of the proteins identified by DDA (Figure 2G). Because DDA used an MS1 acquisition range of 400–1200 m/z, whereas the isolation windows of TMTpro-nDIA covered only 500–900 m/z, we also restricted the precursor-level comparison to 500–900 m/z. Within this range, TMTpro-nDIA recovered 96% of the precursors identified by DDA (Figure S3), suggesting that the difference in the acquisition m/z range was a major contributor to the DDA-exclusive precursor identifications. These results indicate that TMTpro-nDIA substantially expanded identification coverage while retaining most of the identifications obtained by DDA.

We further assessed the reproducibility of protein identifications across the three technical replicates using the Jaccard index (Figure 2H). The within-method Jaccard indices ranged from 0.87 to 0.88 for TMTpro-nDIA and from 0.76 to 0.77 for DDA, indicating that TMTpro-nDIA yielded more consistent protein identification sets across replicate runs. In contrast, the between-method Jaccard indices ranged from 0.28 to 0.30. These lower values were partly attributable to the difference in the size of the identification sets, because the union of protein identifications across the three technical replicates was approximately 2.4 times larger for TMTpro-nDIA than for DDA.

Taken together, these results show that TMTpro-nDIA achieved greater identification coverage while providing more reproducible protein identifications than DDA.

### Co-isolation Interference and PIF-Based Assessment of Precursor Purity

In DIA-native identification, a precursor is typically associated with multiple candidate MS2 acquisition events within its chromatographic elution range. Variations in isolation window position and chromatographic elution time can give rise to different co-isolation backgrounds for the same precursor across acquisition events. Consequently, although multiple MS2 spectra may contain fragment ion information that supports identification of the target precursor, their precursor isolation purities can differ considerably.

As shown in Figure 3, we selected a representative TMTpro-labeled precursor, VVADAIAK²⁺ (m/z 697.9467), and compared three candidate MS2 acquisition events within approximately 31.10–31.17 min. The corresponding isolation windows covered approximately 697.600–698.400, 698.000–698.800, and 698.400–699.200 m/z, respectively, with progressively shifted isolation positions. All three MS2 spectra contained b- and y-type fragment ions supporting the identification of the target precursor. The PIF of each acquisition event was calculated by interpolating the signal intensities from the preceding and following MS1 scans to the corresponding MS2 acquisition time (see the Experimental Section for details). The PIF values of the three acquisition events were 97.6%, 53.3%, and 37.8%, respectively, demonstrating that the same precursor can have markedly different isolation purities under different co-isolation conditions. In line with these differences in PIF, the reporter-ion signal distributions varied among the three MS2 spectra. At a PIF of 97.6%, the reporter-ion signal ratios were generally consistent with the expected TMTpro reporter-ion channel composition (Figure 3A). When the PIF decreased to 53.3%, some reporter-ion signals deviated from the expected channel composition (Figure 3B). This deviation became more pronounced at a PIF of 37.8% (Figure 3C).

**Figure 3.**
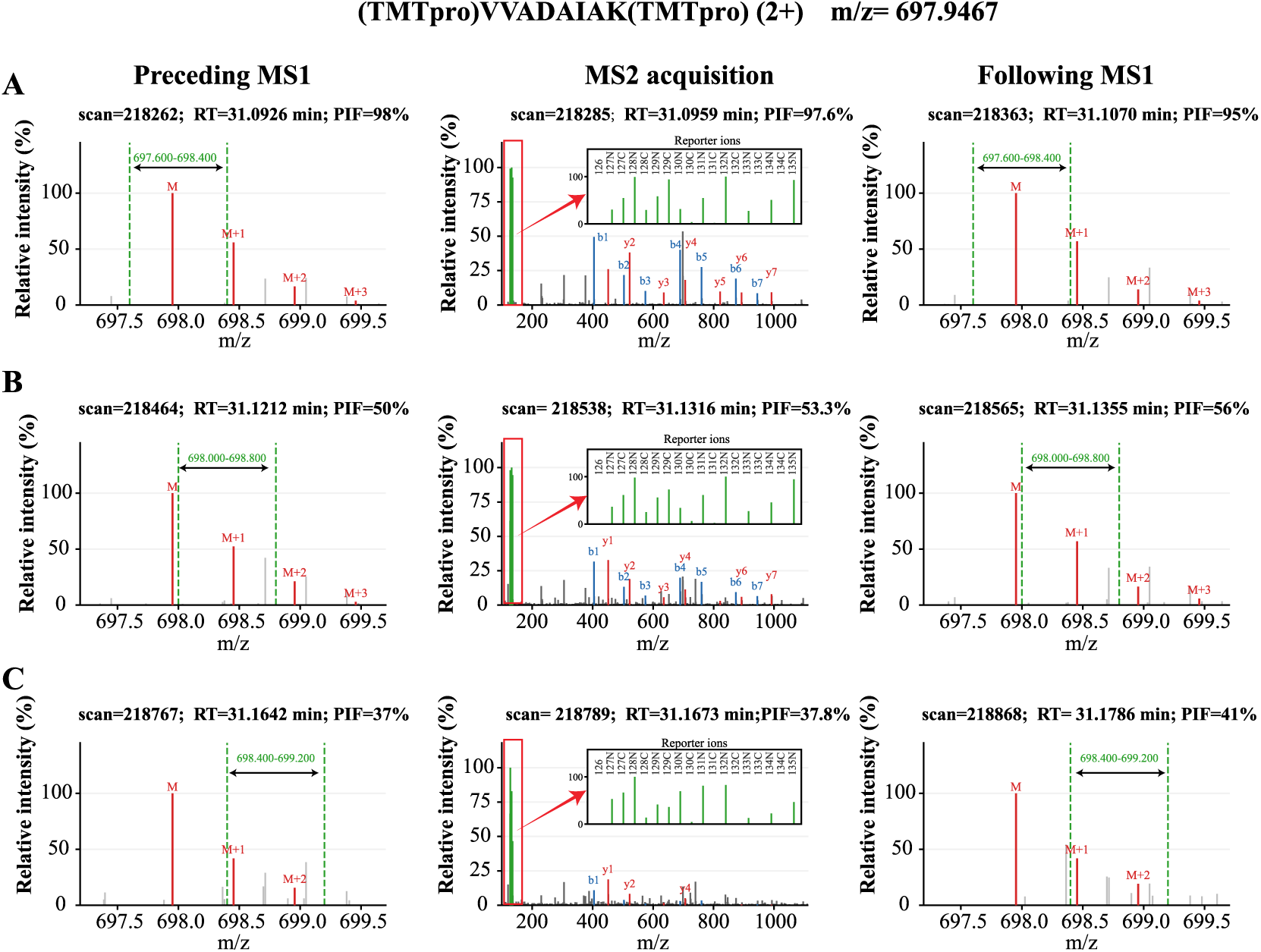
Variation in precursor isolation purity across candidate MS2 acquisition events for the same precursor. Representative MS1 and MS2 spectra of the TMTpro-labeled precursor (TMTpro)VVADAIAK(TMTpro) (2+, m/z = 697.9467) acquired at three different isolation contexts. (A–C) High-, intermediate-, and low-PIF MS2 acquisition events, respectively. In each row, the left and right panels show the preceding and following MS1 scans, respectively, with their corresponding scan numbers, retention times (RTs), and PIF values. The middle panel shows the corresponding MS2 spectrum, with the scan number, RT, and MS2-event-level PIF indicated above. Green dashed lines mark the isolation-window boundaries, and the target precursor isotope peaks (M, M+1, M+2, and M+3) are indicated in the MS1 spectra. The MS2 spectra contain fragment ions supporting precursor identification, with the reporter-ion region enlarged in the inset. The PIF values of the three MS2 acquisition events were 97.6% (A), 53.3% (B), and 37.8% (C), respectively.

To further examine the distribution of precursor isolation purity across the dataset, we analyzed the PIF values of all candidate MS2 acquisition events associated with precursors in a single sample. A total of 52,413 precursors and 280,624 associated candidate MS2 acquisition events were analyzed, corresponding to a mean of 5.35 candidate events per precursor. The PIF values showed a broad distribution, with a median of 25.0% and an interquartile range of 8.6%–55.8%. Acquisition events with PIF ≥50% accounted for 28.7% of all candidate events, whereas only 7.6% reached PIF ≥90% (Figure S4). These results indicate that a considerable proportion of the candidate MS2 acquisition events in this DIA dataset had low precursor isolation purity.

Together, these results indicate that candidate MS2 acquisition events associated with the same precursor can exhibit considerable differences in PIF, leading to differences in reporter-ion signal distribution. Comparing PIF values across the candidate acquisition events of a given precursor allows the selection of MS2 spectra with higher precursor isolation purity, providing a basis for PIF-guided reporter-ion quantification.

### Experimental Validation of Overlapping Narrow-Window Acquisition

To evaluate whether overlapping narrow-window acquisition increases the availability of high-PIF MS2 spectra, we compared overlapping and non-overlapping nDIA at isolation window widths of 0.8, 1.0, and 2.0 Th, using the maximum PIF per precursor and high-PIF precursor coverage as the main evaluation metrics. We first compared the maximum PIF obtained across the candidate MS2 acquisition events for each precursor under the two acquisition strategies (Figure 4A). Overlapping nDIA yielded higher median maximum PIF values at all three isolation window widths. At 0.8, 1.0, and 2.0 Th, the median maximum PIF values were 62.06%, 55.69%, and 36.96% for overlapping nDIA, compared with 60.64%, 51.99%, and 32.86% for non-overlapping nDIA, corresponding to absolute differences of 1.42, 3.70, and 4.10 percentage points, respectively. For both acquisition strategies, the maximum PIF decreased as the isolation window width increased, consistent with the greater potential for precursor co-isolation in wider isolation windows. Notably, the differences in median maximum PIF between the two strategies increased with isolation window width, indicating that the advantage of overlapping nDIA in precursor isolation purity increases with window width within the range examined. To further evaluate the availability of high-purity MS2 spectra, we calculated the proportion of precursors with at least one MS2 spectrum meeting a given PIF threshold, referred to as high-PIF precursor coverage (Figure 4B). At a PIF threshold of ≥70%, the high-PIF precursor coverage was 43.23%, 37.74%, and 23.31% for overlapping nDIA at 0.8, 1.0, and 2.0 Th, respectively, compared with 42.30%, 35.44%, and 20.72% for non-overlapping nDIA. The corresponding absolute differences were 0.93, 2.30, and 2.59 percentage points. Similar trends were observed at other PIF thresholds (≥50%, ≥60%, and ≥80%). High-PIF precursor coverage decreased with increasing isolation window width for both acquisition strategies, but overlapping nDIA consistently yielded higher coverage at the same window width.

**Figure 4.**
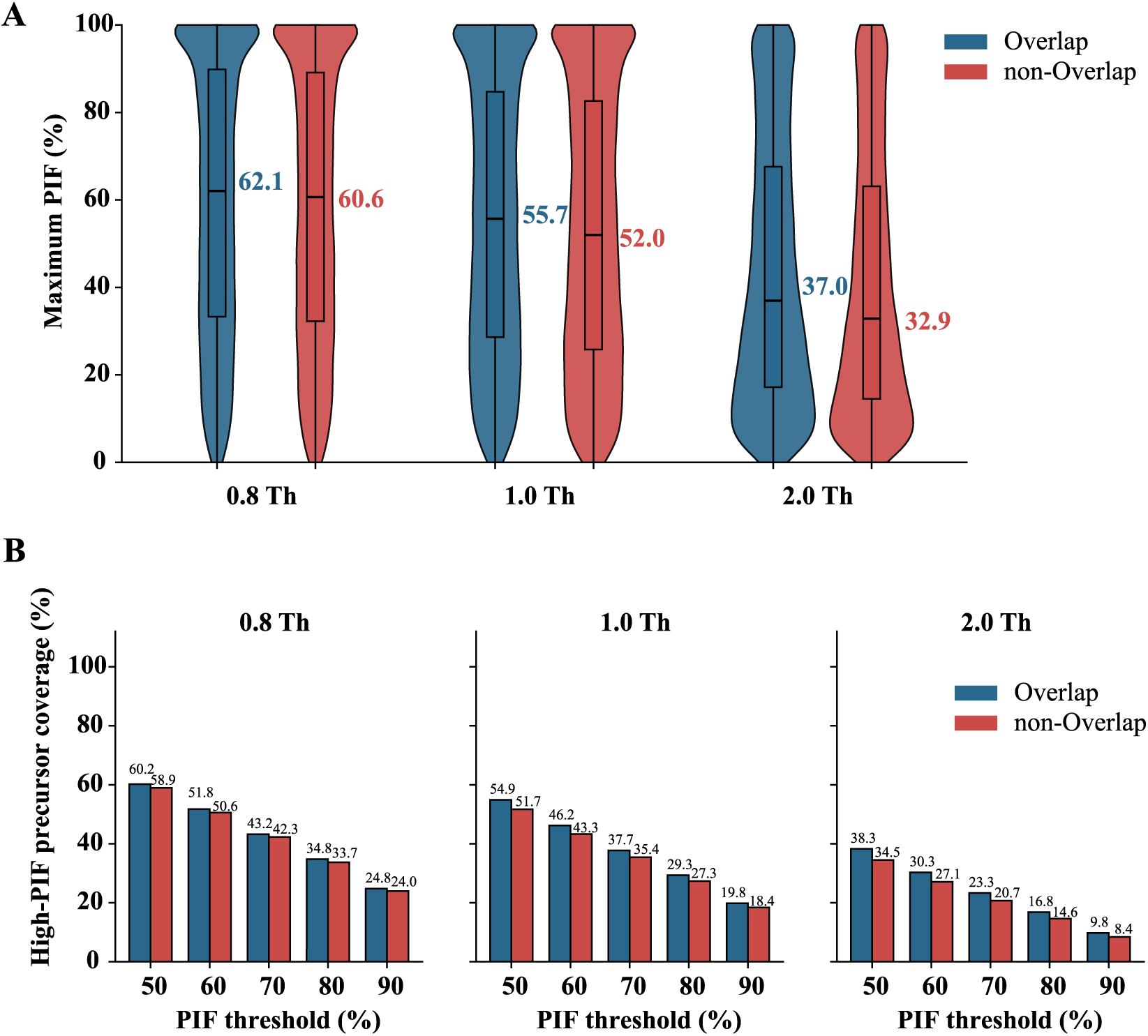
Overlapping narrow-window acquisition increases the availability of high-PIF MS2 spectra. (A) Distributions of the maximum PIF obtained for each precursor across its candidate MS2 acquisition events under overlapping and non-overlapping nDIA with isolation window widths of 0.8, 1.0, and 2.0 Th. Violin plots show the distributions of maximum PIF, with embedded box plots and numerical labels indicating the median values. (B) High-PIF precursor coverage at PIF thresholds ranging from 50% to 90% for the three isolation window widths. High-PIF precursor coverage was defined as the percentage of precursors with at least one candidate MS2 acquisition event exceeding the specified PIF threshold.

To assess whether the maximum PIF was influenced by the number of candidate MS2 acquisition events available for each precursor, we further compared the number of candidate events per precursor between overlapping and non-overlapping nDIA (Figure S5). At isolation window widths of 0.8, 1.0, and 2.0 Th, the median numbers of candidate MS2 acquisition events were 8 vs. 7, 8 vs. 7, and 8 vs. 8 for overlapping and non-overlapping nDIA, respectively. These results indicate that the number of candidate events differed only slightly, suggesting that the higher maximum PIF and high-PIF precursor coverage obtained with overlapping nDIA cannot be explained solely by an increase in the number of candidate MS2 acquisition events.

Together, these results show that overlapping narrow-window acquisition yielded higher maximum PIF values and greater high-PIF precursor coverage with similar numbers of candidate MS2 acquisition events. These findings support the use of shifted isolation windows to provide complementary isolation contexts and increase the availability of high-PIF MS2 spectra, providing an acquisition basis for the subsequent PIF-guided spectrum selection and reporter-ion quantification.

### Optimization of Quantitative Quality Control in TMTpro-nDIA

Although overlapping narrow-window acquisition increased the availability of high-PIF MS2 spectra, selecting the spectrum with the highest PIF for each precursor may still not provide sufficient precursor isolation purity for accurate reporter-ion quantification. Using the *E. coli*/HeLa two-proteome mixture, we evaluated quantitative performance against the theoretical *E. coli* abundance ratios of 2:8 and 4:8 in channels with and without exogenous interference at reporter-ion mass spacings of 6.3 mDa and 1.0 Da. When only the highest-PIF spectrum was selected for each precursor and no additional quality filtering was applied, the median log₂ ratios for the 2:8 and 4:8 ratios reached only 41%–43% and 49%–61% of the theoretical values, respectively, in channels with exogenous interference. In contrast, 95%–98% of the theoretical log₂ ratios were recovered in channels without exogenous interference (Figure S6). The quantitative deviations were generally similar at the two reporter-ion mass spacings. These results indicate that selecting the highest-PIF spectrum alone was insufficient to mitigate ratio compression caused by co-isolation interference, highlighting the need to evaluate the effect of PIF thresholds on quantitative performance.

To determine a PIF threshold that balances quantitative accuracy and quantitative coverage, we evaluated the median absolute log₂ ratio error, defined as the median absolute difference between the measured and the theoretical log₂ ratios, together with precursor and protein retention at different PIF thresholds (Figure 5A, B). As the PIF threshold increased, quantitative errors generally decreased across all four experimental conditions. The reduction in error was more pronounced in channels with exogenous interference, whereas relatively small changes were observed in channels without exogenous interference, indicating that higher precursor isolation purity reduces quantitative errors caused by co-isolation interference. At a PIF threshold of ≥70%, the median absolute log₂ ratio error decreased by 15.6%–21.7% across the four conditions relative to the condition without additional quality filtering, with precursor and protein retention of approximately 46% and 67%, respectively. Further increasing the threshold to PIF ≥75% reduced the quantitative error by a further 2.1%–3.4%, whereas precursor and protein retention decreased to approximately 42% and 63%, respectively. Considering the improvement in quantitative accuracy and the associated loss of quantitative coverage, we selected PIF ≥70% as the working threshold for subsequent analyses.

**Figure 5.**
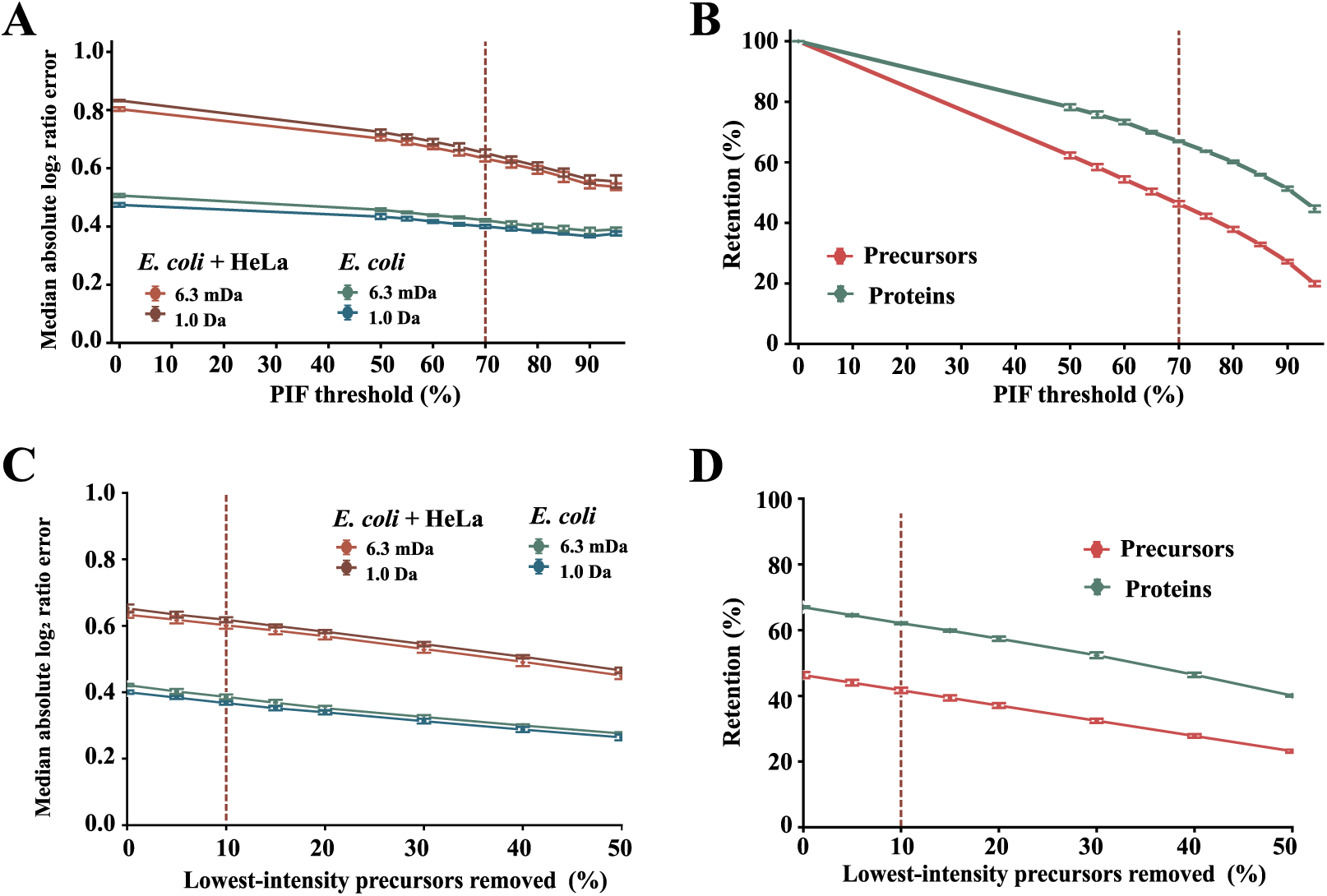
Optimization of PIF- and intensity-based quality control for TMTpro-nDIA quantification. (A, B) Effects of PIF thresholds on the median absolute log₂ ratio error (A) and precursor and protein retention (B). (C, D) Effects of removing the lowest-intensity 0–50% of precursors on the median absolute log₂ ratio error (C) and retention (D) following PIF ≥70% filtering. Quantitative errors were evaluated in channels with (*E. coli* + HeLa) and without (*E. coli*) exogenous interference, with adjacent reporter-ion channels occupied at 6.3 mDa spacing (127N–129C) or unoccupied, resulting in approximately 1.0 Da spacing between occupied channels (130N–135N). Precursor intensity was defined as the minimum reporter-ion intensity across the 12 TMTpro channels. Retention was calculated relative to the initial dataset before PIF and intensity filtering. Vertical dashed lines indicate the selected filtering conditions of PIF ≥70% and removal of the lowest-intensity 10% of precursors.

PIF reflects the relative signal contribution of the target precursor within an isolation window but does not account for the absolute intensity of reporter-ion signals. Even at high precursor isolation purity, quantification of low-intensity reporter ions may still be affected by limited ion counts and measurement noise. Therefore, after PIF filtering at ≥70%, we used the minimum reporter-ion intensity across the 12 channels of each precursor to evaluate the effect of removing low-intensity precursors on quantitative error and coverage (Figure 5C, D). As the proportion of removed precursors increased, the median absolute log₂ ratio error continued to decrease across all four experimental conditions, but precursor and protein retention also decreased. Removing the 10% of precursors with the lowest minimum reporter-ion intensities further reduced the quantitative error by 0.032–0.036 log₂ units relative to PIF filtering alone, with precursor and protein retention of 41.7% and 62.1%, respectively. Increasing the removed fraction to 20% produced a further reduction in quantitative error of 0.027–0.033 log₂ units, whereas precursor and protein retention decreased to 36.1% and 57.4%, respectively. On the basis of this trade-off between quantitative accuracy and coverage, we adopted PIF ≥70% combined with removal of the lowest-intensity 10% of precursors as the quantitative quality control strategy for TMTpro-nDIA.

### Evaluation of Quantitative Performance of TMTpro-nDIA

We compared the quantitative performance of TMTpro-nDIA and DDA in terms of quantitative coverage, accuracy, and precision. To determine whether TMTpro-nDIA retained its coverage advantage after quality filtering, we included two DDA controls: unfiltered DDA, without additional purity or intensity filtering, and filtered DDA, obtained by applying an isolation interference threshold of ≤30%, comparable to PIF ≥70%, followed by removal of the lowest-intensity 10% of precursors. After quality filtering, TMTpro-nDIA quantified a mean of 16,682 precursors and 4,861 proteins, representing increases of approximately 21% and 24%, respectively, compared with unfiltered DDA (13,830 precursors and 3,924 proteins) (Figure 6A). Under comparable quality filtering, the precursor and protein coverage of TMTpro-nDIA was approximately 63% and 51% higher, respectively, than that of filtered DDA. These results indicate that, despite the loss of quantitative coverage caused by purity and intensity filtering, TMTpro-nDIA retained its coverage advantage at the quantitative level.

**Figure 6.**
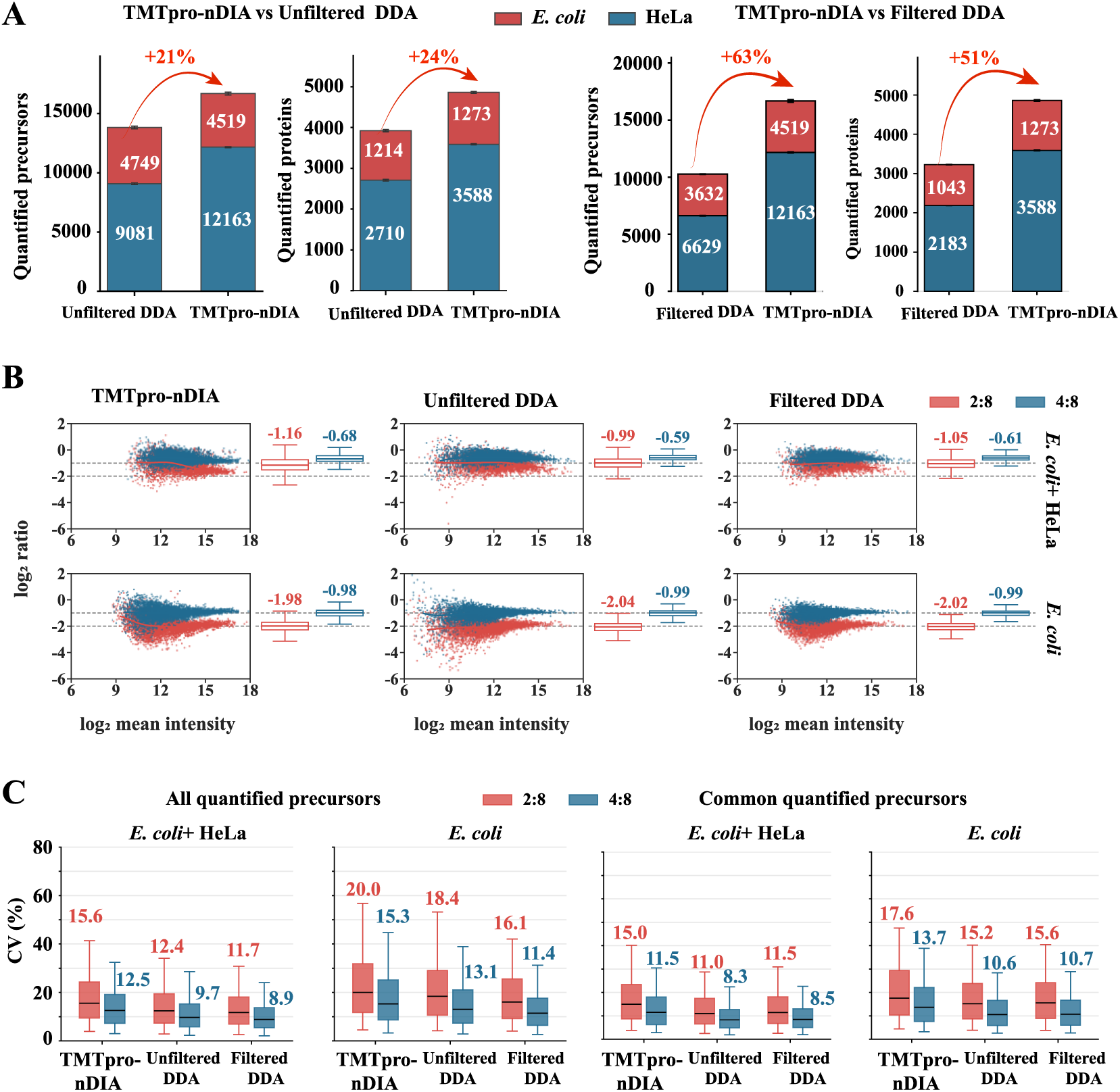
Evaluation of the quantitative performance of TMTpro-nDIA compared with DDA. (A) Numbers of quantified precursors and proteins obtained with TMTpro-nDIA, unfiltered DDA, and filtered DDA. Unfiltered DDA represents DDA without additional purity or intensity filtering, whereas filtered DDA was subjected to an isolation interference threshold of ≤30% followed by removal of the lowest-intensity 10% of precursors. Stacked bars show species-specific quantitative coverage, and the percentages indicate the relative increases in quantitative coverage achieved with TMTpro-nDIA compared with the corresponding DDA controls. (B) Quantitative accuracy of TMTpro-nDIA, unfiltered DDA, and filtered DDA for the theoretical *E. coli* abundance ratios of 2:8 and 4:8 in channels with (*E. coli* + HeLa) and without (*E. coli* only) exogenous interference. MA plots show the measured log₂ ratios as a function of log₂ mean intensity, with adjacent box plots summarizing the ratio distributions. Dashed horizontal lines indicate the theoretical log₂ ratios, and numerical labels indicate the median values. (C) Distributions of the coefficients of variation (CVs) of precursor-level quantitative ratios across three technical replicates. Comparisons were performed for precursors quantified in all three technical replicates under each quantification condition (left) and for the 1,094 precursors commonly quantified under all three conditions (right). Numerical labels indicate median CVs. In panels B and C, red and blue represent the 2:8 and 4:8 abundance ratios, respectively.

Because the quantitative performance was generally similar at reporter-ion mass spacings of 6.3 mDa and 1.0 Da (Figures S7 and S8), the results from the two mass spacings were combined. Using the theoretical *E. coli* abundance ratios of 2:8 and 4:8 as references, we compared the quantitative accuracy of TMTpro-nDIA, unfiltered DDA, and filtered DDA in channels with and without exogenous interference (Figure 6B). In channels without exogenous interference, the median log₂ ratios were −1.98 and −0.98 for TMTpro-nDIA, −2.04 and −0.99 for unfiltered DDA, and −2.02 and −0.99 for filtered DDA, respectively. The absolute differences between the median and theoretical log₂ ratios did not exceed 0.04 for any of the three workflows, showing that TMTpro-nDIA yielded median quantitative ratios comparable to those of DDA in channels without exogenous interference. In channels with exogenous interference, all three conditions exhibited considerable ratio compression. However, the median log₂ ratios obtained with TMTpro-nDIA (−1.16 and −0.68) were closer to the theoretical values than those obtained with unfiltered DDA (−0.99 and −0.59) or filtered DDA (−1.05 and −0.61). Notably, TMTpro-nDIA still showed less ratio compression under comparable purity and intensity filtering. This result is consistent with the design of overlapping narrow-window acquisition, which provides complementary isolation contexts to reduce co-isolation interference and therefore benefits PIF-guided spectrum selection.

Although TMTpro-nDIA partially reduced ratio compression, considerable deviations from the theoretical ratios remained in channels with exogenous interference. To determine whether more stringent purity filtering could further reduce the remaining quantitative bias, we increased the PIF threshold from 70% to 80%, 90%, and 95% while maintaining the removal of the lowest-intensity 10% of precursors (Figure S9). In channels with exogenous interference, the median log₂ ratio for the 2:8 abundance ratio changed from −1.16 to −1.24, −1.32, and −1.36, respectively, whereas the measured ratios in channels without exogenous interference remained close to their theoretical values. Raising the PIF threshold from 90% to 95% moved the median log₂ ratio only 0.04 closer to the theoretical value, whereas the number of quantified *E. coli* precursors decreased from 2,615 to 1,922, a reduction of approximately 27%. These results indicate that higher precursor isolation purity reduced residual ratio compression further, but more stringent purity filtering caused a continued loss of quantitative coverage. Interference-related quantitative bias was not fully eliminated within the range of PIF thresholds examined.

To further evaluate quantitative precision, we calculated the coefficient of variation (CV) of the quantitative ratios for each *E. coli* precursor across three technical replicates (Figure 6C). For the precursors quantified in all three technical replicates of each workflow, the median CVs of TMTpro-nDIA for the 2:8 and 4:8 ratios were 15.6% and 12.5% in channels with exogenous interference and 20.0% and 15.3% in channels without exogenous interference, respectively. These values were higher than those obtained with both unfiltered and filtered DDA. To account for differences in quantitative coverage and precursor composition among the workflows, we also compared the 1,094 precursors quantified by all three workflows. Within this common precursor set, the median CVs of TMTpro-nDIA were 15.0% and 11.5% in channels with exogenous interference and 17.6% and 13.7% in channels without exogenous interference, respectively, and remained higher than those of both DDA controls. These results suggest that the lower quantitative precision of TMTpro-nDIA cannot be fully explained by differences in precursor composition among the workflows and may be related to ion statistics and to differences in MS2 sampling across technical replicates. In addition, all three workflows showed lower median CVs in channels with exogenous interference than in the corresponding channels without it, possibly because relatively stable co-isolated signals reduced the relative variation in the quantitative ratios. Lower CVs in the presence of exogenous interference therefore do not necessarily indicate higher quantitative accuracy.

Overall, TMTpro-nDIA achieved greater quantitative coverage after quality filtering, yielded median quantitative ratios comparable to those of DDA in channels without exogenous interference, and showed less ratio compression in the presence of co-isolation interference. However, its quantitative precision across technical replicates remained lower than that of DDA. These results show that the combination of overlapping narrow-window acquisition and PIF-guided spectrum selection can expand the coverage of TMTpro-based multiplexed quantification while partially reducing systematic quantitative bias caused by co-isolation interference. Improving quantitative precision therefore remains an important direction for further method development.

### Optimization of Key Acquisition Parameters and Performance Trade-offs in TMTpro-nDIA

To evaluate the effects of key acquisition parameters on the analytical performance of TMTpro-nDIA, we systematically examined how isolation window width, LC gradient duration, and sample loading amount affected identification coverage, quantitative coverage, accuracy, and precision. We first compared identification and quantification performance at isolation window widths of 0.8, 1.0, and 2.0 Th. The number of identified precursors increased with isolation window width for both overlapping and non-overlapping nDIA. For overlapping nDIA, the number of identified precursors increased from 50,048 at 0.8 Th to 59,535 at 2.0 Th, representing an increase of approximately 19%, while the number of identified proteins increased by approximately 8% (Figure 7A). After quantitative quality filtering, however, the number of quantified precursors showed the opposite trend, decreasing from 16,580 at 0.8 Th to 10,901 at 2.0 Th, a reduction of approximately 34%. Notably, the differences in precursor identification counts between the two acquisition strategies were only 0.3%–1.1% before quality filtering, whereas overlapping nDIA yielded approximately 3.6%–14.0% more quantified precursors after filtering. These results indicate that increased identification coverage does not necessarily translate into greater quantitative coverage and that overlapping nDIA retained more quantified precursors after quality filtering at the same isolation window width. Quantitative accuracy analysis further showed that ratio compression in channels with exogenous interference became more pronounced as the isolation window width increased, with the median log₂ ratios for both the 2:8 and 4:8 ratios deviating further from the theoretical values (Figure 7D). Meanwhile, CVs decreased with increasing isolation window width (Figure S10A, B), but the lower CVs were accompanied by greater ratio compression and reduced quantitative coverage. Among the isolation window widths examined, overlapping nDIA with 0.8 Th isolation windows provided a more favorable combination of quantitative coverage and accuracy.

**Figure 7.**
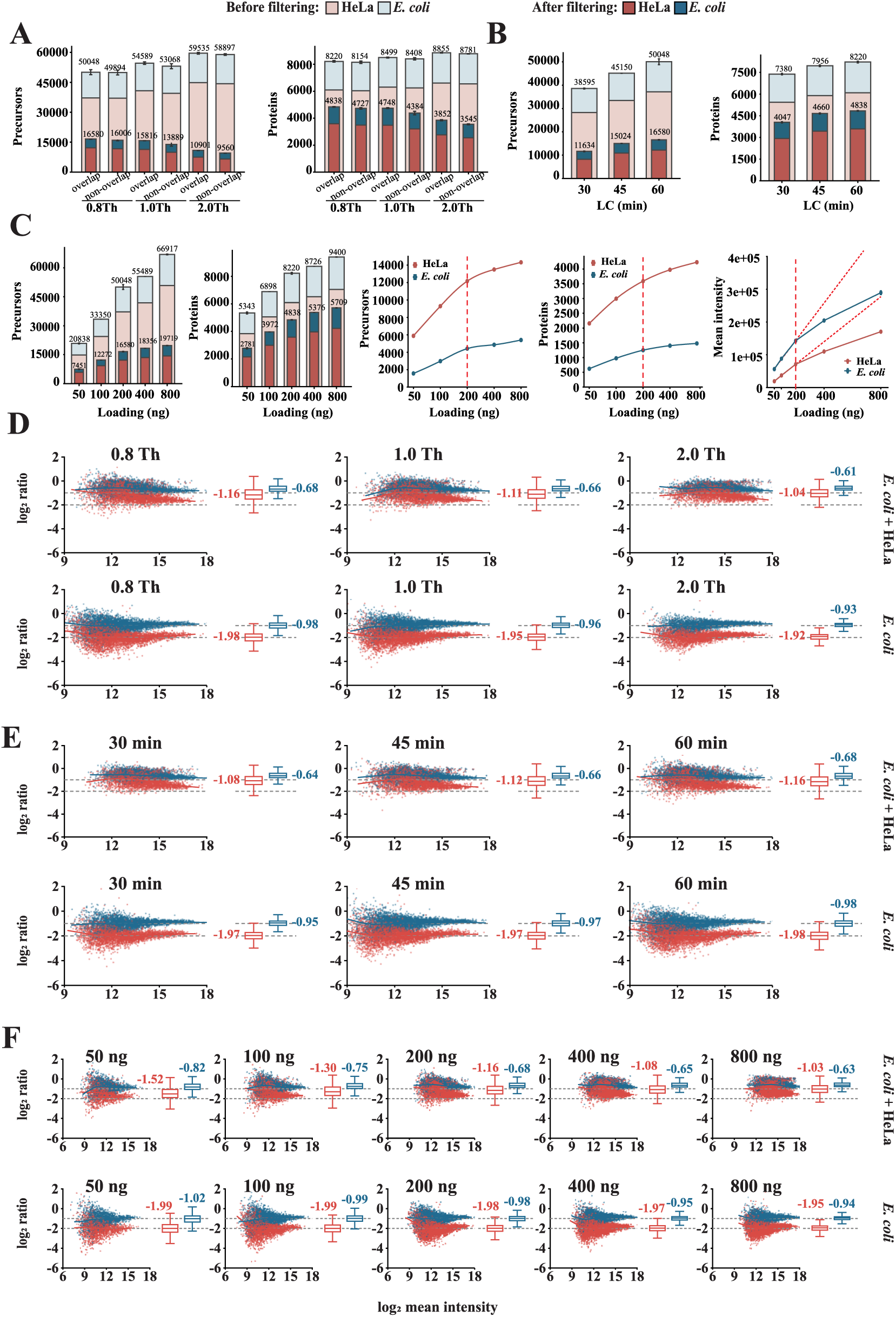
Optimization of key acquisition parameters and evaluation of performance trade-offs in TMTpro-nDIA. (A) Numbers of precursors and proteins before and after quantitative quality filtering for overlapping and non-overlapping nDIA at isolation window widths of 0.8, 1.0, and 2.0 Th. (B) Numbers of precursors and proteins before and after quantitative quality filtering at LC gradient durations of 30, 45, and 60 min using overlapping nDIA with 0.8 Th isolation windows. (C) Effects of sample loading amount (50–800 ng) on identification coverage, quantitative coverage, and mean reporter-ion intensity using overlapping nDIA with 0.8 Th isolation windows and a 60 min LC gradient. Line plots show the numbers of quantified precursors and proteins and the mean reporter-ion intensities for HeLa and *E. coli*. Vertical dashed lines indicate the selected sample loading amount of 200 ng. In panels A–C, light- and dark-colored bars represent the numbers before and after quantitative quality filtering, respectively, with species-specific contributions indicated by different colors. (D–F) Quantitative accuracy at different isolation window widths (D), LC gradient durations (E), and sample loading amounts (F). MA plots and adjacent box plots show the distributions of measured log₂ ratios for the theoretical *E. coli* abundance ratios of 2:8 (red) and 4:8 (blue) in channels with (*E. coli* + HeLa) and without (*E. coli* only) exogenous interference. Horizontal dashed lines indicate the theoretical log₂ ratios, and numerical labels indicate the median values.

Using overlapping nDIA with 0.8 Th isolation windows, we further compared LC gradients of 30, 45, and 60 min, which yielded 11,634, 15,024, and 16,580 quantified precursors, respectively. Extending the gradient from 30 to 45 min increased quantitative coverage by approximately 29%, whereas further extending it to 60 min resulted in an additional increase of only approximately 10% (Figure 7B), indicating diminishing gains in quantitative coverage with longer gradients. As the gradient duration increased, the measured ratios in channels with exogenous interference approached the theoretical values to a limited extent, whereas those in channels without exogenous interference remained close to the theoretical values across all gradient durations (Figure 7E). Meanwhile, CVs increased with gradient duration (Figure S10C, D). Compared with the 60 min gradient, the 45 min gradient retained approximately 91% of the precursor quantitative coverage while shortening the gradient by 25% and yielding lower CVs. Thus, the 45 min gradient is more suitable for experiments prioritizing analytical throughput, whereas the 60 min gradient is preferable when greater quantitative coverage is desired.

Using overlapping nDIA with 0.8 Th isolation windows and a 60 min LC gradient, we evaluated sample loading amounts of 50, 100, 200, 400, and 800 ng. The number of quantified precursors increased from 7,451 at 50 ng to 16,580 at 200 ng, representing an increase of approximately 123%. Further increasing the sample loading amount to 800 ng yielded an additional increase of only approximately 19% (Figure 7C). Reporter ion intensities also increased nonlinearly with the sample loading amount. Between 50 and 200 ng, reporter-ion intensities increased considerably with loading; however, a 4-fold increase in loading from 200 to 800 ng produced only approximately 2.4- and 2.0-fold increases in the mean reporter-ion intensities for HeLa and *E. coli*, respectively. Meanwhile, ratio compression in channels with exogenous interference became more pronounced with increasing sample loading, with the median log₂ ratios for both the 2:8 and 4:8 ratios deviating further from the theoretical values. In channels without exogenous interference, the measured ratios remained close to their theoretical values between 50 and 200 ng, whereas slight ratio compression was observed at 800 ng (Figure 7F). CVs decreased with increasing sample loading, but further reductions in CVs were limited above 200 ng (Figure S10E, F). Thus, although increasing the sample loading improved quantitative coverage and reporter-ion intensities, the additional gains diminished and were accompanied by greater ratio compression. Within the range examined, a sample loading amount of 200 ng provided a favorable balance among quantitative coverage, signal intensity, quantitative accuracy, and precision.

Overall, isolation window width, LC gradient duration, and sample loading amount affected different aspects of TMTpro-nDIA performance, requiring a balance among quantitative coverage, accuracy, precision, and analytical throughput. Within the parameter ranges examined, we recommend overlapping narrow-window acquisition with 0.8 Th isolation windows, LC gradients of 45–60 min, and a sample loading amount of 200 ng. These settings provide a reference for subsequent TMTpro-nDIA experiments and can be adjusted according to sample complexity, available instrument time, and specific research objectives.

## CONCLUSIONS

In this study, we developed TMTpro-nDIA, which integrates overlapping narrow-window acquisition, DIA-native identification, and PIF-guided reporter-ion quantification. Together with the accompanying TMTpro-nDIA Analyzer software, this method establishes an integrated workflow from direct identification using raw DIA data to TMTpro-based multiplexed quantification. The underlying idea is that PIF heterogeneity among the candidate MS2 acquisition events of a precursor can be turned to advantage: overlapping acquisition provides complementary isolation contexts, and the spectrum with the highest PIF is then selected for quantification. Compared with non-overlapping nDIA, overlapping nDIA increased the maximum PIF and the coverage of high-PIF precursors while achieving similar identification coverage and greater quantitative coverage after quality filtering. In the *E. coli*/HeLa two-proteome mixture, TMTpro-nDIA identified approximately 3.3 and 2.2 times as many precursors and proteins, respectively, as DDA. After combined PIF and reporter-ion intensity filtering, the precursor and protein quantitative coverage of TMTpro-nDIA remained 63% and 51% higher, respectively, than that of DDA under comparable filtering conditions. Furthermore, TMTpro-nDIA yielded median quantitative ratios comparable to those of DDA in channels without exogenous interference and exhibited less ratio compression in channels with exogenous interference. Taken together, these results demonstrate that the coordinated design of acquisition and quantitative spectrum selection can translate the identification depth advantage of DIA into greater multiplexed quantitative coverage while partially mitigating quantitative bias caused by co-isolation interference.

TMTpro-nDIA nevertheless has several limitations: ratio compression, loss of quantitative coverage upon quality filtering, and lower quantitative precision across technical replicates than that of DDA. Future work could integrate precursor isolation purity, reporter-ion intensity, and chromatographic features to optimize quantitative spectrum selection, and could explore reporter-ion deconvolution across complementary isolation contexts to make better use of the quantitative information contained in multiple MS2 acquisition events. Advances in mass spectrometry instrumentation could also further improve the performance of TMTpro-nDIA. High-resolution ion mobility separation could provide an additional dimension for precursor selection, faster MS2 acquisition could support narrower isolation windows while maintaining sufficient chromatographic sampling, and greater ion utilization efficiency and detection sensitivity could improve quantitative precision for low-abundance proteins. Combined advances in both data analysis strategies and instrumentation may further improve quantitative coverage, accuracy, and precision and extend the applicability of TMTpro-nDIA to low-input and large-scale proteomics. Overall, this study provides a methodological framework for integrating isobaric labeling with DIA through the coordinated design of acquisition and quantification strategies.

## ASSOCIATED CONTENT

### Data Availability

The raw mass spectrometry proteomics data generated in this study have been deposited to the ProteomeXchange Consortium via the iProX partner repository, under the iProX accession number IPX0020747000 and the ProteomeXchange dataset identifier PXD088265 (ProteomeCentral Data and Tools).

### Code Availability

The source code of TMTpro-nDIA Analyzer is publicly available at https://github.com/Yck711/TMTpro-nDIA-Quantification and has been archived at Zenodo under the version-specific DOI https://doi.org/10.5281/zenodo.24329647.

### Supporting Information

The Supporting Information is available free of charge and includes Supplementary Table S1 (XLSX), which lists the isolation window ranges and offsets for the 0.8, 1.0, and 2.0 Th configurations, and Supplementary Figures S1–S10 (PDF).

### Author Contributions

Xiaolian Ning performed the data analysis and wrote the initial draft of the manuscript.

Jiaqin Chen and Lin Huang performed the experiments. Chengkun Yu and Yuqi Zhu analyzed the data and developed the TMTpro-nDIA Analyzer software. Xumin Zhang and Siqi Liu conceived and supervised the study and revised the manuscript. All authors discussed the results and approved the final version of the manuscript.

### Funding Sources

This work was supported by the National Natural Science Foundation of China (32271495), the Noncommunicable Chronic Diseases-National Science and Technology Major Project (2026ZD0557200), and the Research Fund of the State Key Laboratory of Genetics and Development of Complex Phenotypes, Fudan University.

## ACKNOWLEDGMENTS

We thank the Proteomics Platform of the State Key Laboratory of Genetics and Development of Complex Phenotypes for LC-MS/MS analysis.

