## Supplementary Figures S1-S10 for "TMTpro-nDIA: Precursor Purity-Guided Reporter-Ion Quantification with Overlapping Narrow Windows for High-Throughput Multiplexed Proteomics"

* Corresponding Authors:
Xumin Zhang, xumin_zhang@fudan.edu.cn; Siqi Liu, siqiliu@genomics.cn

### TABLE OF CONTENTS



**Figure S1 ……………………………………………………………………………S3**

**Figure S2 ……………………………………………………………………………S4**

**Figure S3 ……………………………………………………………………………S5**

**Figure S4 ……………………………………………………………………………S6**

**Figure S5 ……………………………………………………………………………S7**

**Figure S6 ……………………………………………………………………………S8**

**Figure S7 ……………………………………………………………………………S9**

**Figure S8 ……………………………………………………………………………S10**

**Figure S9 ……………………………………………………………………………S11**

**Figure S10 …………………………………………………………………… S12-S13**

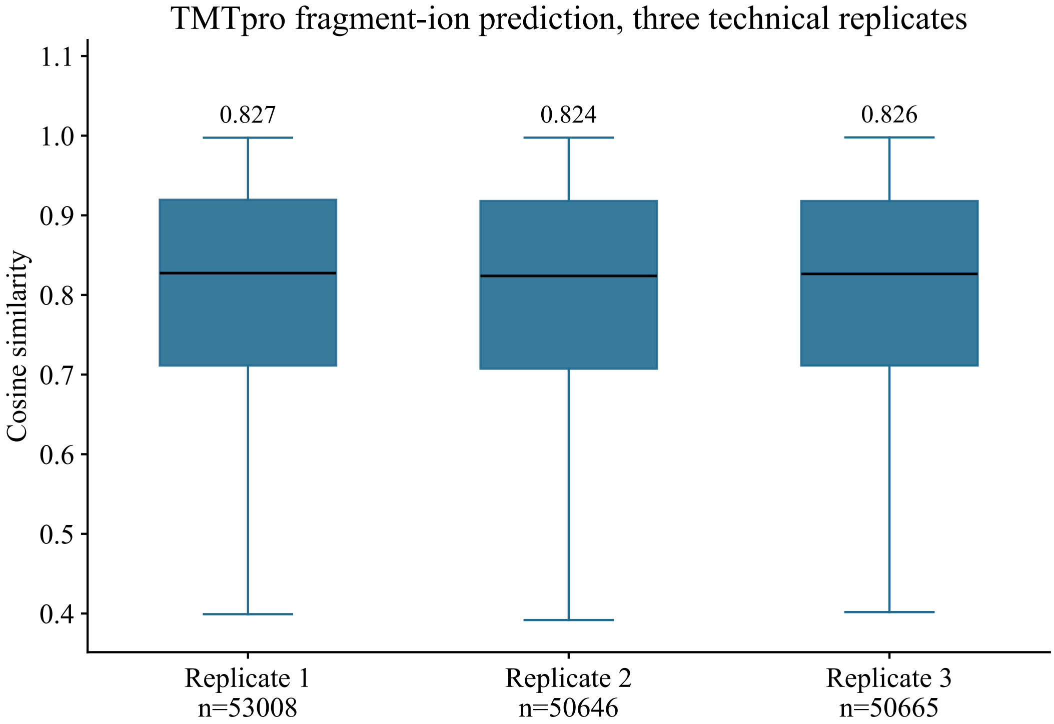


**Figure S1.** Cosine similarity between DIA-NN-predicted fragment ion spectra and experimental MS2 spectra. Each box represents one TMTpro-nDIA technical replicate of the *E. coli* + HeLa mixture. All precursors identified in that injection (Q value $\leq 0.01$; charge states 2–4; n = 53,008, 50,646, and 50,665 for the three replicates) were included. Similarity was calculated using only the b/y ions retained in the DIA-NN predicted library, matched one-to-one to experimental peaks within a 20 ppm mass tolerance, excluding the reporter-ion region (m/z 120–140) and unfragmented precursors. Boxes indicate the interquartile range, horizontal lines within boxes indicate medians, and whiskers extend to 1.5× the interquartile range. Median similarity was 0.827, 0.824, and 0.826 for the three replicates.

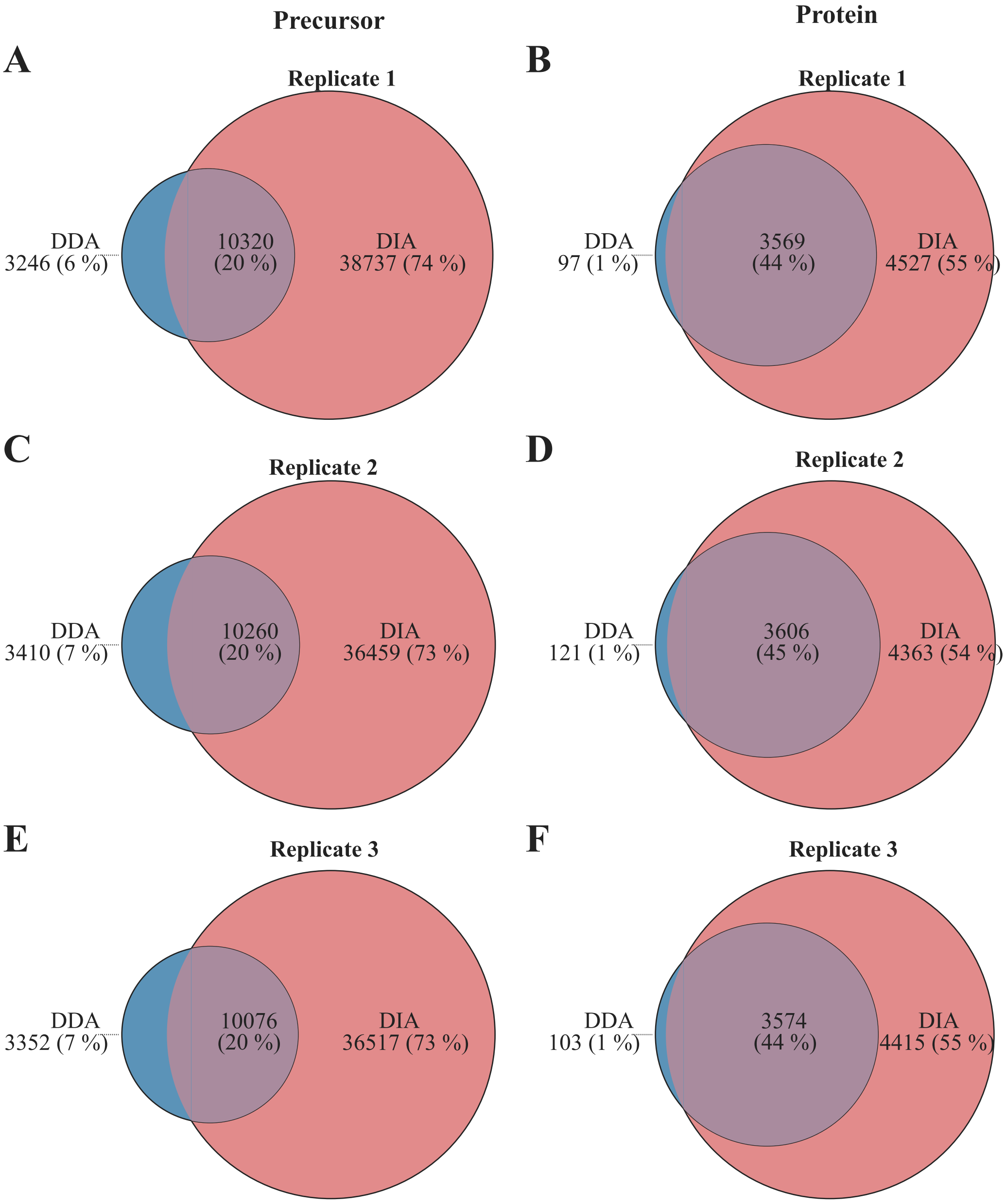


**Figure S2.** Comparison of DDA and DIA identifications across three replicates. Panels A, C, and E show precursor identifications, whereas panels B, D, and F show protein identifications. Blue represents identifications unique to DDA, red represents identifications unique to DIA, and purple represents identifications shared between the two methods. Circle areas are proportional to the corresponding identification counts, and overlap areas are proportional to the numbers of shared identifications. Numbers indicate counts and percentages relative to the total identifications in each panel.

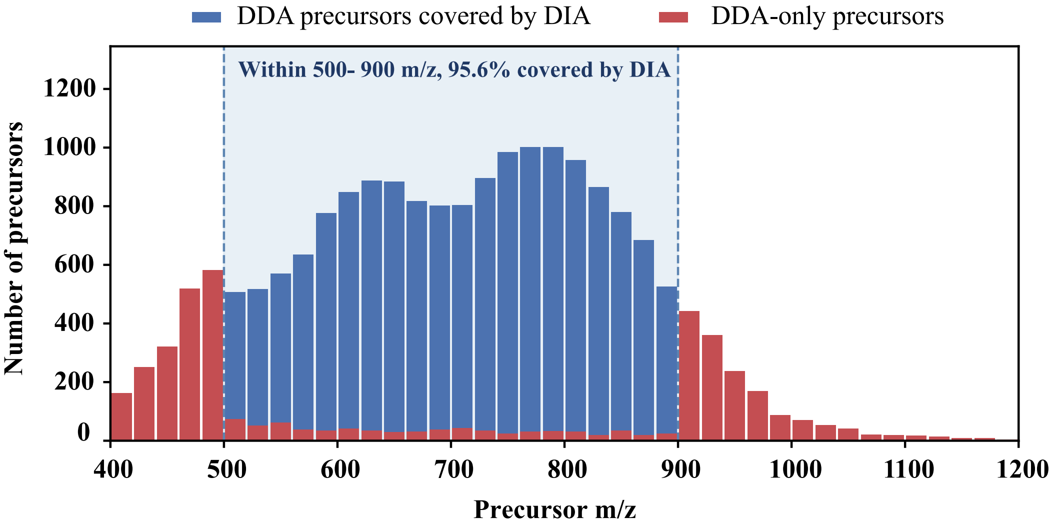


**Figure S3.** Coverage of DDA-identified precursors by DIA across the m/z range. m/z distribution of DDA-identified precursors (n = 19,835) in the TMTpro 18-plex *E. coli*/HeLa mixture. Blue, DDA precursors also identified by DIA; red, DDA-only precursors. The shaded region marks the 500–900 m/z range spanned by the DIA isolation windows; dashed lines indicate the window boundaries. Overall, DIA covered 79.4% of DDA precursors, rising to 95.6% within 500–900 m/z.

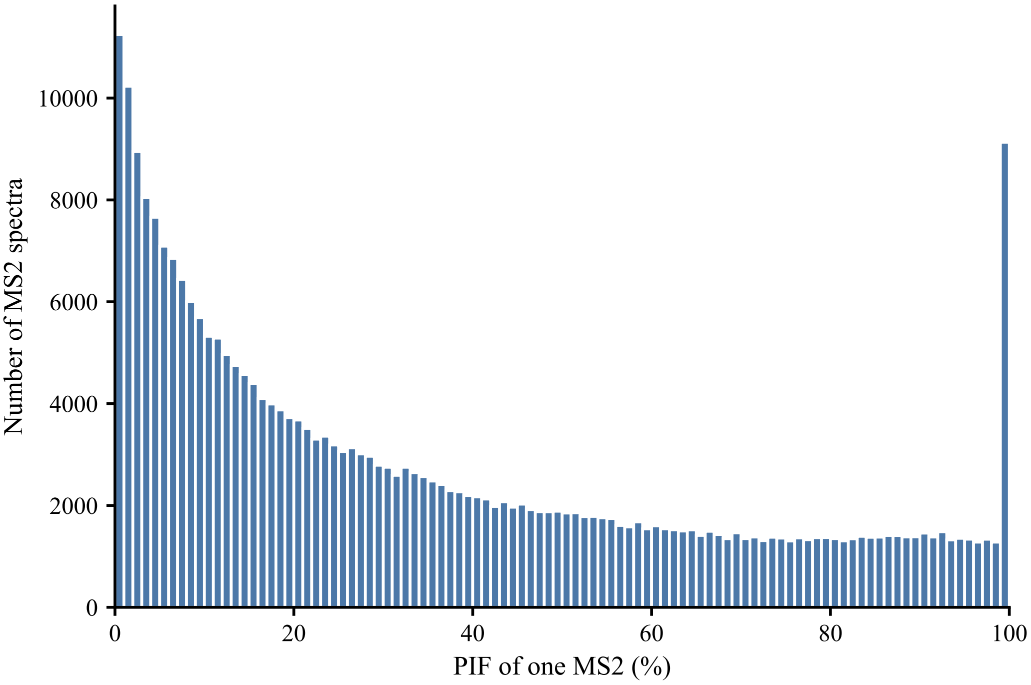


**Figure S4.** Distribution of precursor isolation purity (PIF) across candidate MS2 acquisition events. Each bar is 1 percentage point wide, and bar height represents the number of MS2 spectra. The histogram summarizes 280,624 candidate MS2 spectra from 52,413 identified precursors acquired with 0.8-Th overlapping isolation windows. Median PIF was 25.0% (interquartile range, 8.6–55.8%); 28.7% of spectra had PIF ≥50%, and 7.6% had PIF ≥90%.

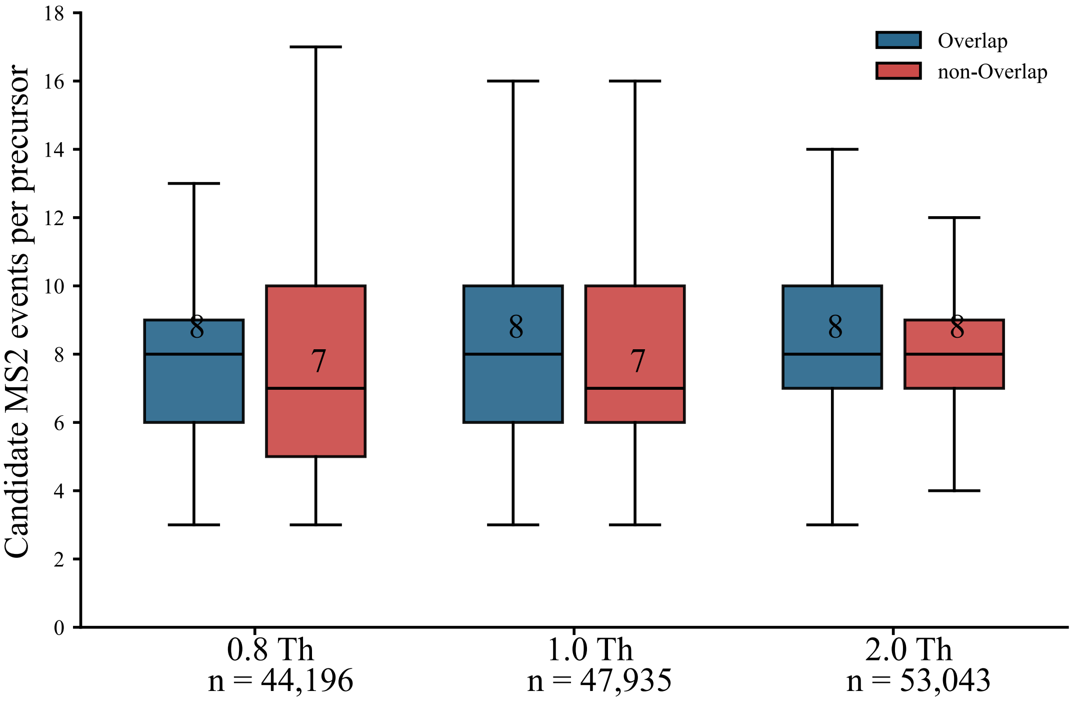



**Figure S5.** Number of candidate MS2 acquisition events per precursor identified in both the overlapping-window and non-overlapping-window acquisitions. Boxes show the median and interquartile range; whiskers extend to 1.5 times the interquartile range, and outliers are omitted. Blue and red boxes denote overlap and non-overlap acquisition, respectively. For the matched precursors, the median number of candidate MS2 events was 8 (overlap) and 7 (non-overlap) at 0.8 Th (n = 44,196), 8 and 7 at 1.0 Th (n = 47,935), and 8 and 8 at 2.0 Th (n = 53,043).

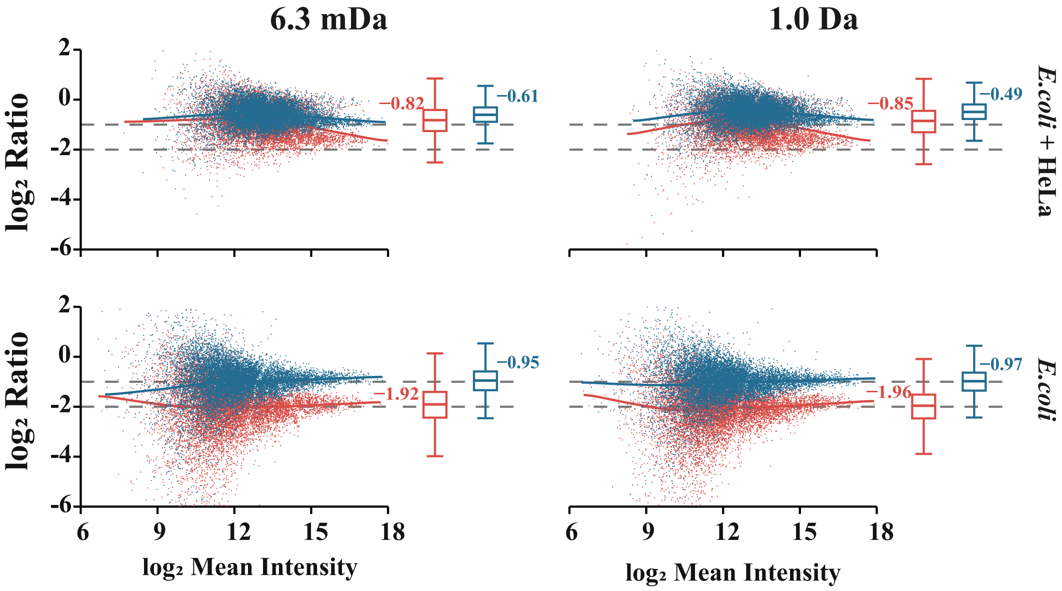


**Figure S6.** Baseline quantitative performance of the 6.3 mDa and 1.0 Da reporter-ion sets. For each identified *E. coli* precursor, the MS2 spectrum with the highest PIF was selected for reporter-ion extraction. No PIF or intensity filtering was applied; only precursors with valid signals in all 12 reporter-ion channels were retained. Ratio-versus-intensity plots show measured $log_2$ ratios as a function of mean $log_2$ intensity for *E. coli* + HeLa channels (top) and *E. coli*-specific channels (bottom). The left and right columns correspond to the 6.3 mDa and 1.0 Da reporter-ion sets, respectively. Red and blue indicate the 2:8 and 4:8 ratios, respectively; dashed lines denote the theoretical $log_2$ ratios of −2 and −1. Smoothed curves show median ratios across intensity bins, and boxplots summarize the overall ratio distributions with median values labeled.

.

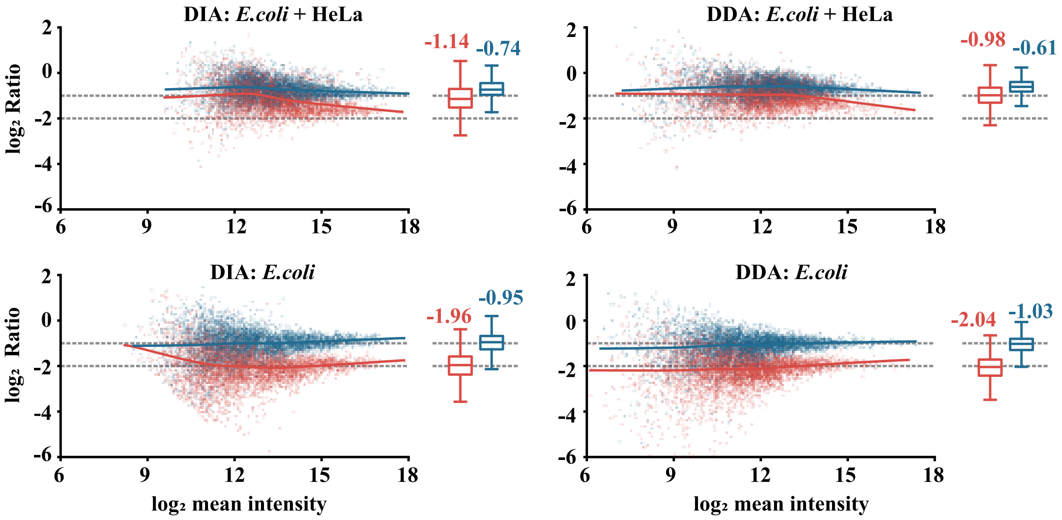


**Figure S7**. Quantitative accuracy of TMTpro-nDIA and DDA in the 6.3 mDa reporter-ion group. Quantitative performance was evaluated using known *E. coli* mixing ratios in the TMTpro 18-plex *E. coli*/HeLa model. Data from one representative technical replicate are shown; the other two technical replicates showed comparable trends. For TMTpro-nDIA, only *E. coli* precursors passing the PIF threshold (≥70%) and intensity filtering (removal of the lowest 10%) were included. DDA precursors were analyzed without additional PIF- or intensity-based filtering. Each point represents one quantified *E. coli* precursor. The x-axis shows the $\log_2$ mean intensity of the two reporter-ion channels being compared, and the y-axis shows the measured $\log_2$ ratio. Red and blue represent the 2:8 and 4:8 ratios, respectively. Gray dashed lines indicate the theoretical $\log_2$ ratios (−2 and −1), and solid curves show the smoothed trends across intensity. Boxplots summarize the ratio distributions, with median values indicated above; boxes represent the interquartile range (IQR), and whiskers extend to 1.5 × IQR. Top panels show channels with exogenous interference (*E. coli* + HeLa), and bottom panels show channels without exogenous interference (*E. coli* only). Left and right panels show TMTpro-nDIA and DDA results, respectively. The reporter-ion ratios were 127N/128N (2:8) and 127C/128N (4:8) for channels with exogenous interference, and 128C/129C (2:8) and 129N/129C (4:8) for channels without exogenous interference.

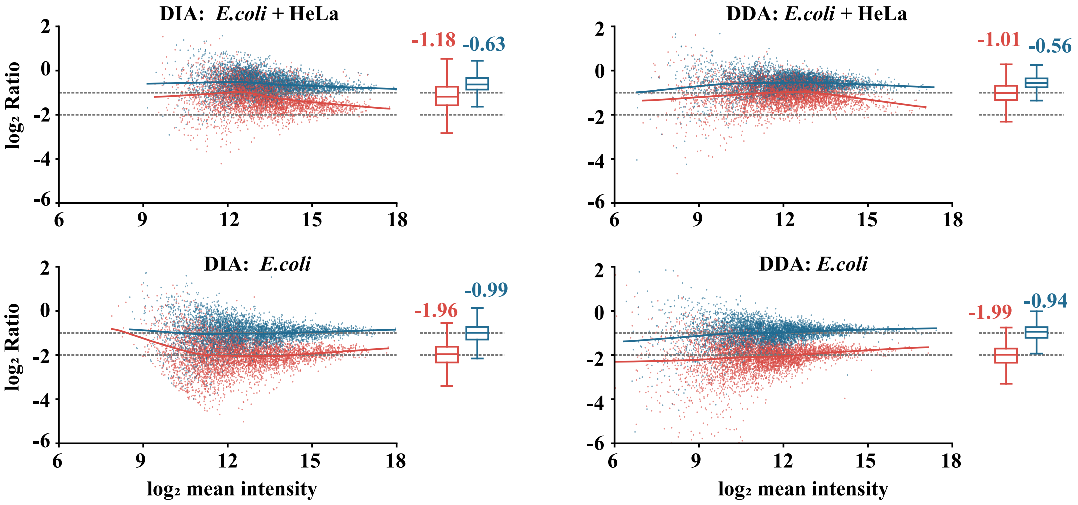


**Figure S8**. Quantitative accuracy of TMTpro-nDIA and DDA in the 1.0 Da reporter-ion group. Quantitative performance was evaluated using known *E. coli* mixing ratios in the TMTpro 18-plex *E. coli*/HeLa model. Data from one representative technical replicate are shown; the other two technical replicates showed comparable trends. For TMTpro-nDIA, only *E. coli* precursors passing the PIF threshold ($\geq 70\%$) and intensity filtering (removal of the lowest 10%) were included. DDA precursors were analyzed without additional PIF- or intensity-based filtering. Each point represents one quantified *E. coli* precursor. The x-axis shows the $\log_2$ mean intensity of the two reporter-ion channels being compared, and the y-axis shows the measured $\log_2$ ratio. Red and blue represent the 2:8 and 4:8 ratios, respectively. Gray dashed lines indicate the theoretical $\log_2$ ratios ($-2$ and $-1$), and solid curves show the smoothed trends across intensity. Boxplots summarize the ratio distributions, with median values indicated above; boxes represent the interquartile range (IQR), and whiskers extend to 1.5 × IQR. Top panels show channels with exogenous interference (*E. coli* + HeLa), and bottom panels show channels without exogenous interference (*E. coli* only). Left and right panels show TMTpro-nDIA and DDA results, respectively. The reporter-ion ratios were 130N/132N (2:8) and 131N/132N (4:8) for channels with exogenous interference, and 133N/135N (2:8) and 134N/135N (4:8) for channels without exogenous interference.

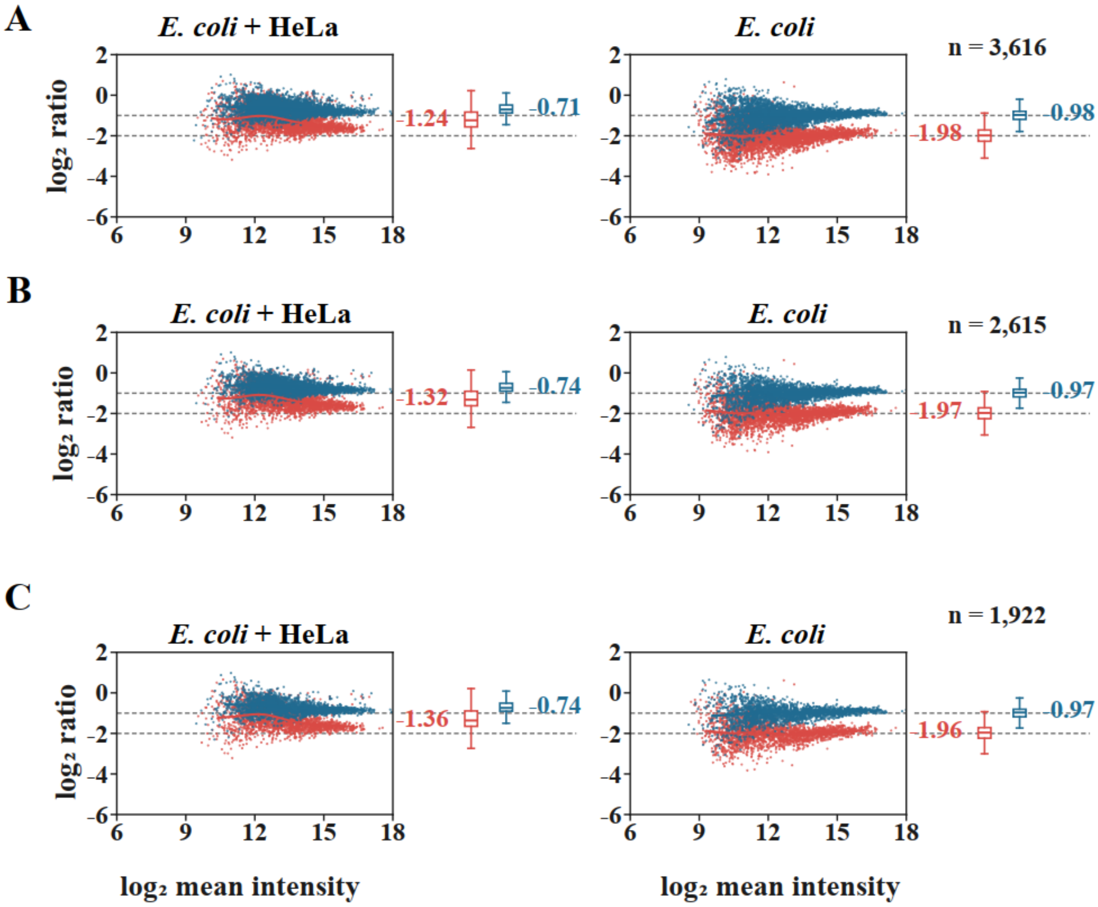


**Figure S9**. Effects of more stringent PIF thresholds on TMTpro-nDIA quantitative performance. (A–C) Distributions of measured $\log_2$ ratios for *E. coli* precursors after applying PIF thresholds of ≥80%, ≥90%, and ≥95%, respectively, followed by removal of the lowest 10% of precursors based on reporter-ion intensity. Quantitative results are shown separately for channels with (*E. coli* + HeLa) and without (*E. coli*) exogenous interference. Red and blue represent the expected abundance ratios of 2:8 and 4:8, respectively. Dashed horizontal lines indicate the theoretical $\log_2$ ratios of −2 and −1. The number of quantified *E. coli* precursors is indicated in each panel.

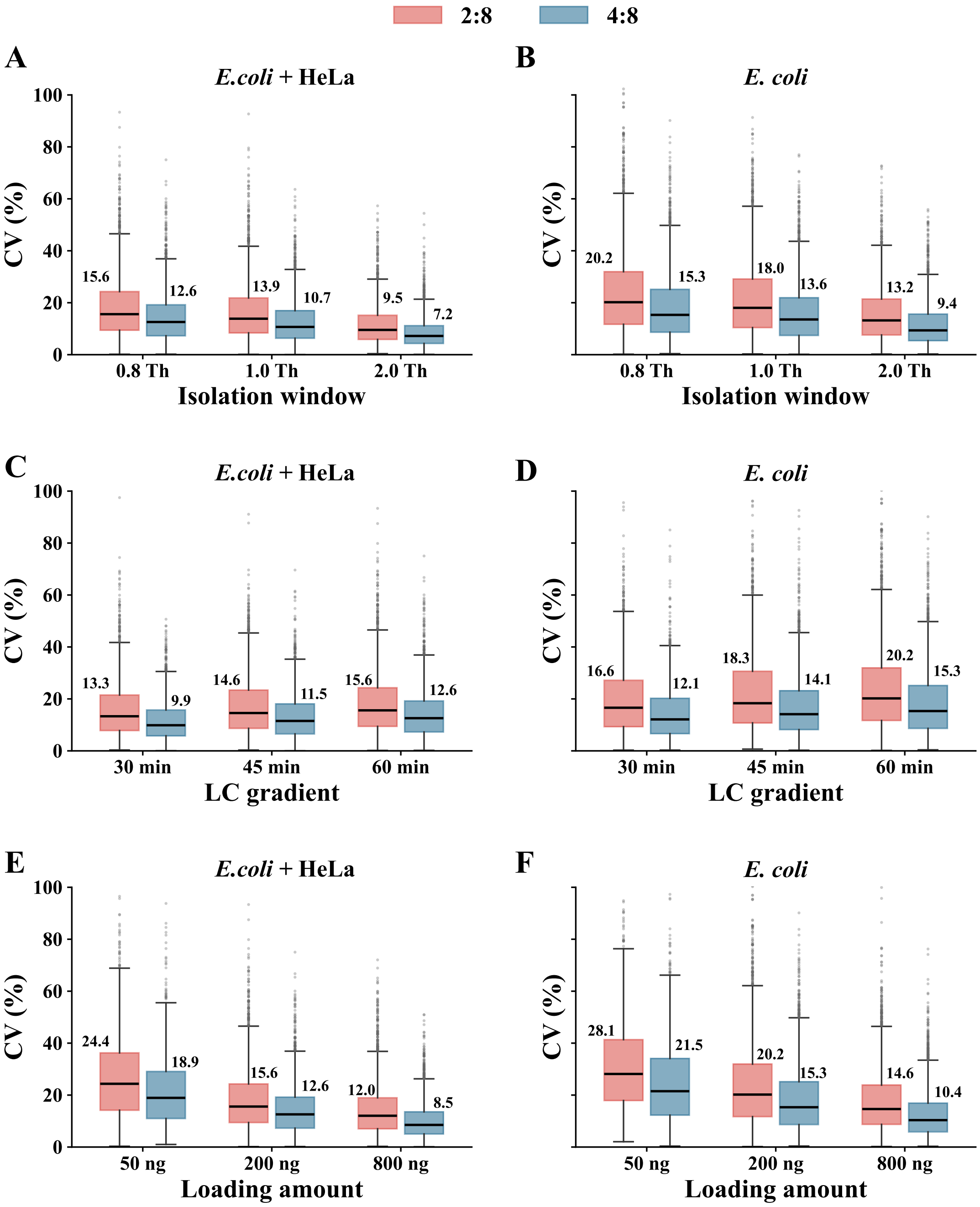


**Figure S10**. Effects of isolation window, LC gradient, and sample loading on the inter-replicate precision of TMTpro-nDIA quantification. *E. coli* precursors were filtered using PIF $\geq$ 70% and removal of the lowest-intensity 10%. For each precursor, CVs were calculated across three technical replicates based on the averaged linear reporter-ion ratios from the 6.3 mDa and 1.0 Da sets. Only precursors with finite, positive ratios in all three replicates were included. Red and blue indicate the 2:8 and 4:8 ratios, respectively. Panels A, C, and E show channels with exogenous interference (*E. coli* +

HeLa), and B, D, and F show channels without exogenous interference (*E. coli* only). (A, B) Overlapping isolation windows of 0.8, 1.0, and 2.0 Th (n = 2,876, 3,058, and 2,462, respectively). (C, D) LC gradients of 30, 45, and 60 min with 0.8 Th overlapping windows (n = 2,053, 2,616, and 2,876, respectively). (E, F) Sample loads of 50, 200, and 800 ng with 0.8 Th overlapping windows and a 60 min gradient (n = 806, 2,876, and 3,559, respectively). The 100 and 400 ng conditions are not shown because only one acquisition was available for each.
